# Phylogenetic, biochemical, and functional evidence for the ancestral origin and widespread distribution of caprolactam biodegradation in the environment

**DOI:** 10.64898/2026.12.11.773215

**Authors:** David A. Rivera-Kohr, Phuong Vo, Lewis Tanner, Damayanti Rodriguez-Ramos, Marco Tonelli, Greg Sabat, Neha Thalpur, Hans Nielsen-Fox, Brian G. Fox, Erica L.-W. Majumder

**Author notes:** Address correspondence to Erica L.-W. Majumder.

## Abstract

Caprolactam is an abundant anthropogenic pollutant from nylon 6 manufacturing that is reported to be readily biodegradable. Yet, despite its recent, and ongoing introduction into the biosphere little is known about the extent and natural capability for caprolactam degradation. Recently, *Paenarthrobacter* sp. CAP02 was isolated from a landfill in Madison, WI and found to use caprolactam as a sole carbon and nitrogen source. Proteomics showed that the apparent caprolactam catabolic pathway was the same as in *Pseudomonas jessenii* strain GO3, the only literature-reported pathway, despite the evolutionary divergence of the two bacteria. *In vitro* enzyme assays validated the activities of the first two enzymes in the pathway—a caprolactamase (CapAB) and a 6-aminohexanoic acid aminotransferase (6AT)—and confirmed the activity of CapAB with caprolactam was strongly simulated by bicarbonate. ^1^H and ^13^C nuclear magnetic resonance showed that CapAB hydrolyzed additional substrates including the natural metabolite N-methylhydantoin, providing insights into the ancestral origin of reaction. Using a filtering bioinformatic approach for caprolactamase gene annotation, we identified over 1,000 bicistronic putative caprolactamase genes in 860 microorganisms from 3 kingdoms, revealing a phylogenetically broad distribution in nature. Phylogenetic analysis of CapAB and related protein sequences revealed an early divergence between caprolactamase clades, indicating diverse functional origins of different caprolactamases. These findings may explain the microbial biodegradability of this anthropogenic pollutant and deliver an improved understanding of caprolactam biodegradation from metabolic, enzymatic, and evolutionary perspectives.

**IMPORTANCE:** Although caprolactam was recently introduced into nature by humans, microorganisms are surprisingly equipped to biodegrade it. Prior to this study, the specific enzymes involved in caprolactam biodegradation had only been reported in one organism. The significance of our research is the identification of “caprolactamase” across many bacterial and archaeal phyla, which may explain the biodegradability of caprolactam. Using nuclear magnetic resonance, we found that the *Paenarthrobacter* sp. caprolactamase acts on N-methylhydantoin, a natural compound that may have been a preferred substrate of caprolactamase ancestors. These findings enhance our understanding of caprolactam metabolism, deliver new biological tools for potential biotechnological and environmental applications while establishing methods for discovering and studying new caprolactamases.

## INTRODUCTION

Roughly 7 million metric tons of caprolactam were produced in 2022, mainly to polymerize into nylon 6 (1). Caprolactam often escapes into the environment through factory wastewater, dust, and vapor (2–4). Caprolactam can also adhere to nylon products, escaping during or after consumer use through aerosolized particles or leaching from water exposure (2–7). Although caprolactam is thought to readily biodegrade in the environment, high concentrations (>1,000 mg/m^3^) can inhibit microbial biodegradation (8–13). Industrial caprolactam concentrations (>1 mg/m^3^) can have adverse neurological, respiratory, dermal, and reproductive effects on humans and other mammals (2–4, 14) as well as inhibitory effects on plant growth (15–17). Furthermore, the hydrolysis of caprolactam is an energetically demanding chemical reaction, which creates a mechanistic challenge for its metabolism (18). Thus, point sources of caprolactam pollution pose potential risks to ecological stability and public health.

There are relatively few reports of microbial growth on caprolactam, with the vast majority coming from the bacterial phyla *Pseudomonadota*, *Actinomycetota*, and *Bacillota* (18–38). These three phyla contain many soil-dwelling bacteria that robustly degrade manmade chemicals; thus, caprolactam degradation could be a microbial evolutionary adaptation to tolerate and utilize anthropogenic chemicals (39). Indeed, caprolactam-degrading organisms have been isolated from environments known to accumulate caprolactam like nylon factory wastewater and polluted soil (20, 22, 23, 25–28, 31–35). However, the genes and enzymes involved in caprolactam metabolism have only been uncovered in one organism: *Pseudomonas jessenii* strain GO3 (18).

In *P. jessenii*, caprolactam metabolism begins with an ATP-dependent hydantoinase called “caprolactamase” (18, 40). This enzyme is an (ɑβ)_2_ heterotetramer composed of an ATP-binding CapA subunit and a Zn^2+^-binding CapB subunit. In one of the proposed caprolactamase mechanisms modeled on a typical hydantoinase reaction, caprolactamase would catalyze the direct reaction of caprolactam with ATP to form phosphocaprolactim (Fig. 1A). However, unlike other hydantoinases, bicarbonate is thought to be required for caprolactamase activity (18). Related enzymes like acetone and acetophenone carboxylases are known to perform ATP-dependent phosphorylation of bicarbonate, and then use carboxyphosphate as an activated intermediate for subsequent carboxylation (41, 42). Thus, in an alternate mechanism, carboxyphosphate would react with caprolactamate to form an activated intermediate, either phosphocaprolactim or carboxycaprolactim (Fig. 1B, C). The activated intermediate would then travel ∼40 Å from the ATP binding site to the CapB active site, where a Zn^2+^-bound hydroxide acts as a nucleophile to hydrolyze the intermediate, forming 6-aminohexanoic acid (6-AHA).

**Figure 1.**
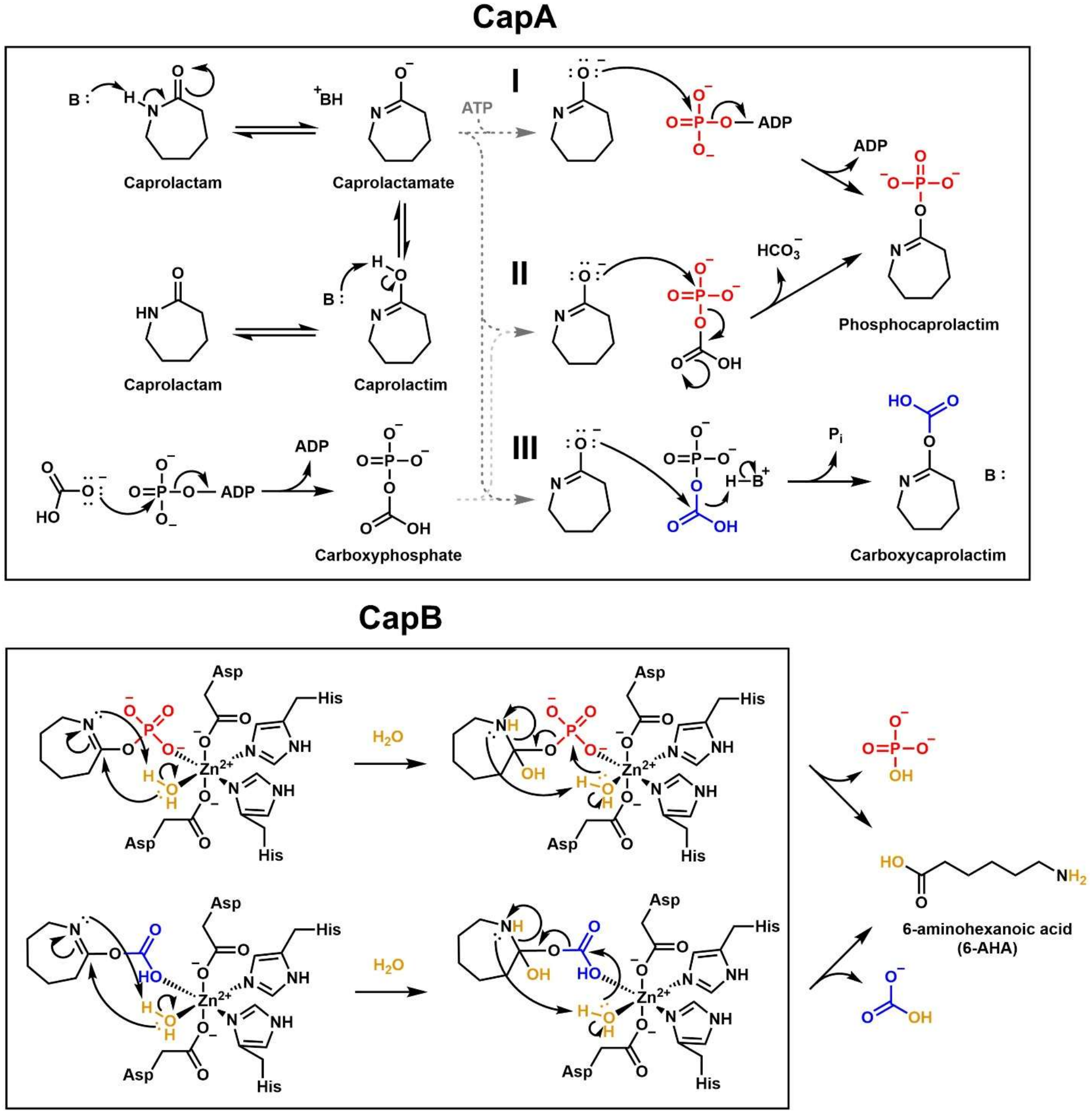
Proposed caprolactamase mechanisms. In the CapA subunit, caprolactam or its tautomer is deprotonated to caprolactamate. I) Caprolactamate attacks the γ-phosphate of ATP to form phosphocaprolactim. II and III) Bicarbonate attacks the γ-phosphate of ATP to form carboxyphosphate, which is attacked by caprolactamate to form either phosphocaprolactim (II) or carboxycaprolactim (III). The lactim intermediate travels to the CapB subunit, where Zn^2+^–OH hydrates and hydrolyzes the lactim, forming 6-aminohexanoic acid.

The second enzyme in the pathway is a PLP-dependent class III aminotransferase (6AT) that transfers the amino group from 6-AHA to pyruvate forming adipic semialdehyde and alanine (18, 43). The remaining enzymes in the caprolactam degradation pathway were identified as putative pathway enzymes from mass spectrometry proteomics (18). These are well-established in other soil-dwelling microbes, and include NAD-dependent dehydrogenase, ATP-dependent CoA ligase, and the enzymes of short chain fatty acid beta oxidation (44). The resulting succinyl-CoA and acetyl-CoA enter central metabolism through the tricarboxylic acid cycle.

In May 2021, we visited Dane County Landfill Site No. 2 to collect plastic and soil samples. Using a selection strategy described in Rivera-Kohr et al. (19), we isolated *Paenarthrobacter* sp. CAP02 that could use caprolactam as a sole carbon and nitrogen source. The isolation of CAP02 and purification of CapAB provided an opportunity to address open questions regarding the reactivity, evolution, and phylogenetic distribution of caprolactamases.

## RESULTS

### *Paenarthrobacter* sp. CAP02 uses caprolactam, nylon 6 degradation products, and 6-aminohexanoic acid as growth substrates

Building from our previous report that CAP02 can utilize caprolactam as a sole carbon and nitrogen source, we tested growth rates at different caprolactam concentrations. CAP02 grew on caprolactam as a sole carbon and nitrogen source at concentrations up to ∼300 mM with the highest maximum specific growth rate occurring at 44 mM (Fig. 2). To further assess the potential of CAP02 for nylon remediation, we hydrolyzed nylon and tested the strain for growth on nylon 6 hydrolysis products mixture. The nylon hydrolysis products were found to contain 6-AHA and other nylon oligomers but not caprolactam (Fig. S1A). CAP02 had similar growth rates on the two tested concentrations of hydrolysis products as sole carbon and nitrogen sources, 1g/L and 5 g/L (Fig. S1B), but the observed growth rate was about half than with caprolactam. Since 6-AHA was identified as a major constituent of the hydrolysis products and is the second molecule in the caprolactam degradation pathway, we also tested the strain for growth on 6-AHA as a sole carbon and nitrogen source (Fig. 2). CAP02 was able to grow on 6-AHA with μ_max_ comparable to caprolactam (0.11 h^-1^). Unlike the decreased growth rate observed on caprolactam with increasing concentration, the high growth rate on 6-AHA was maintained up to 381 mM (μ_max_ = 0.09 h^-1^).

**Figure 2.**
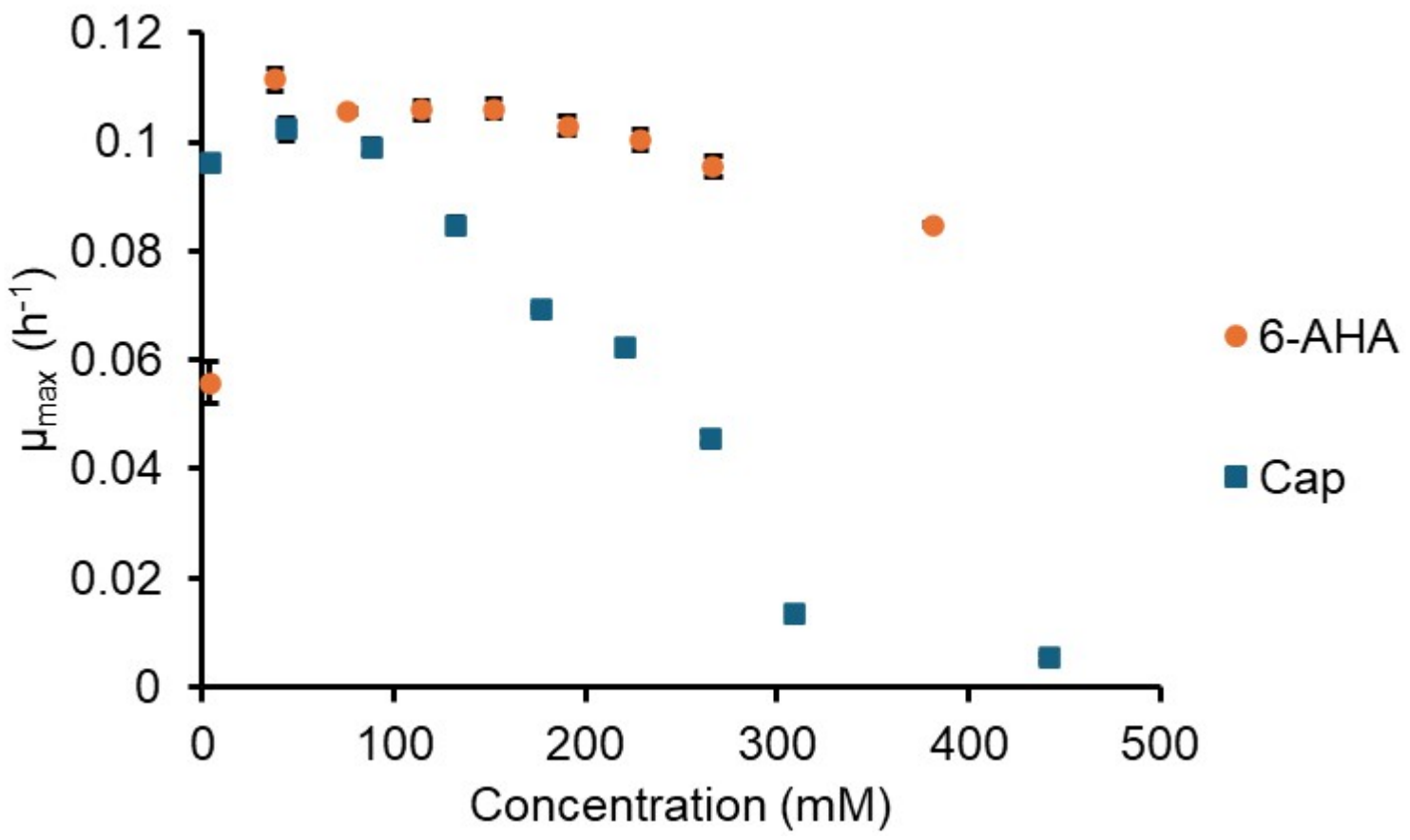
Maximum specific growth rates of *Paenarthrobacter sp.* CAP02. Growth rates shown for various concentrations of caprolactam (Cap; *blue* squares) and 6-aminohexanoic acid (6-AHA; *orange* circles) provided as the sole carbon and nitrogen source. Error bars represent standard errors of (n = 3) biological replicates.

### *Panearthrobacter* sp. CAP02 contains a complete caprolactam biodegradation pathway

To identify caprolactam catabolic pathway enzymes, mass spectrometry proteomics was used to study CAP02 grown in media containing either caprolactam or glucose/ammonium chloride as sole sources of nitrogen and carbon. Overall, 1,376 proteins were detected in CAP02 grown in either condition, with 47 proteins significantly up-regulated and 4 significantly down-regulated on caprolactam (p < 0.00189, >1.5-fold change in expression, Fig. 3, S2A). 1,263 proteins were expressed in both conditions, 83 proteins were expressed only during growth on caprolactam, and 20 proteins were expressed only during growth on glucose/ammonium chloride (Fig. S2B). Enzymes matching the description for each member of the KEGG caprolactam degradation pathway were up-regulated by over 2.5-fold when CAP02 was grown on caprolactam, indicating CAP02 has a caprolactam metabolic pathway functionally analogous to that in *P. jessenii* (Fig. 3, Table S1). The first enzymatic step is the hydantoinase (caprolactamase), followed by the class III (6-aminohexanoic acid) aminotransferase. The significantly up-regulated CAP02 genes annotated hydantoinase A and B in our draft genome (GenBank MEQ4564362.1 and MEQ4564363.1, respectively) overlapped by 4 nucleotides (Fig. S3), indicating a bicistronic mRNA similar to the *capA* and *capB* genes of the *P. jessenii* caprolactamase, which were separated by 36 nucleotides (18). The up-regulated hydantoinases had 35% (CapA) and 29% (CapB) amino acid sequence identity with the corresponding *P. jessenii* caprolactamase proteins (*Pj*CapAB). Similarly, the up-regulated CAP02 class III aminotransferase (6AT, GenBank MEQ4568388.1) had 32% amino acid sequence identity with the *P. jessenii* 6-AHA aminotransferase (*Pj*AT).

**Figure 3.**
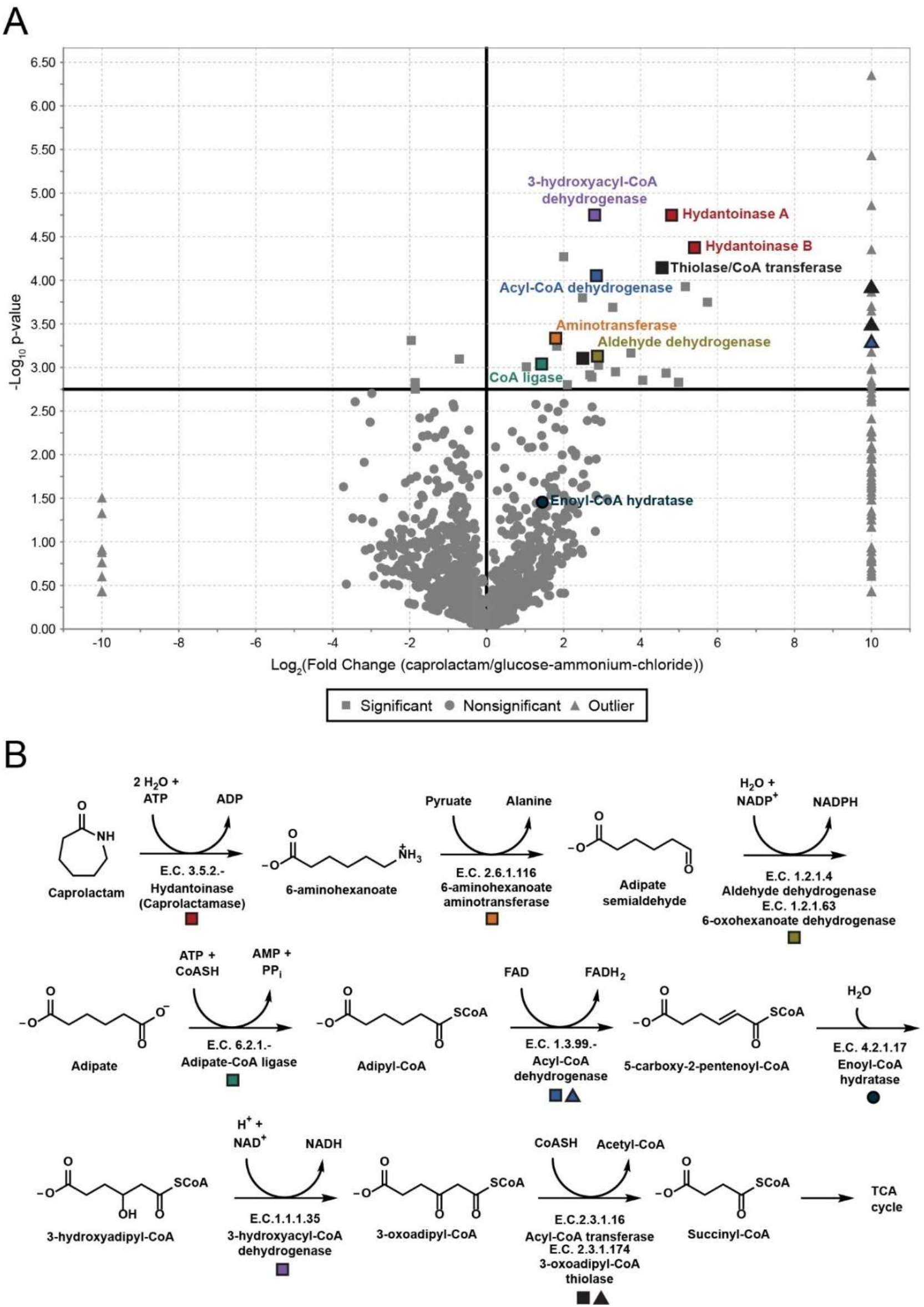
Mass spectrometry proteomics of CAP02 caprolactam metabolism. A) Volcano plot of mass spectrometry proteomics for cells grown on caprolactam versus glucose/ammonium chloride. Proteins that were up-regulated on caprolactam have positive values on the *x*-axis while proteins that were up-regulated on glucose/ammonium chloride have negative values. Squares represent proteins that were significantly up-regulated (*t*-test with Benjamini-Hochberg test correction, raw p-value < 0.00189 and fold change > 1.5 significance level, n = 3 replicates), triangles represent proteins that were only present in one condition, circles represent proteins that were not significantly up-regulated. Bolded and colored shapes represent proteins in the KEGG caprolactam metabolic pathway that were either significantly up-regulated or the most up-regulated of proteins with similar annotations: hydantoinase (*red*), aminotransferase (*orange*), aldehyde dehydrogenase (*yellow-green*), CoA ligase (*blue-green*), acyl-CoA dehydrogenase (*blue*), enoyl-CoA hydratase (*dark blue*), 3-hydroxyacyl-CoA dehydrogenase (*purple*), thiolase/CoA transferase (*black*). B) KEGG caprolactam metabolic pathway with corresponding bolded and colored shapes used in the volcano plot.

For some enzymes in the caprolactam catabolic pathway, multiple proteins with matching annotations were upregulated, indicating potential functional redundancy in caprolactam metabolism. A total of 5 hydantoinase or oxoprolinase proteins were expressed during growth on caprolactam, as were 16 aminotransferase or transaminase proteins (Table S1). There were two acyl-CoA dehydrogenases and four thiolase/CoA transferases that were significantly up-regulated on caprolactam (p < 0.00189). While an enoyl-CoA hydratase was up-regulated by ∼3-fold on average, high variation led to a non-statistically significant up-regulation on caprolactam.

In addition to revealing catabolic enzymes, mass spectrometry proteomics provided insights into how CAP02 adapted to growth on caprolactam. One ABC transporter substrate-binding protein, four MFS transporters, and two transcriptional regulators were only expressed during growth on caprolactam, highlighting their potential role in cellular import and pathway expression (Table S1). We further analyzed cells grown on 6-AHA to determine which adaptations were specific to caprolactam and not downstream metabolites. Cells grown on 6-AHA significantly down-regulated the caprolactamase (CapAB) compared to cells grown on caprolactam (p < 0.00189, >8-fold difference) (Table S1), indicating that CapAB expression was sensitive to the presence of caprolactam. The previously mentioned BlaI/MecI/CopY family transcriptional regulator was not expressed on 6-AHA, while a TetR/AcrR family transcriptional regulator was expressed on 6-AHA and glucose/ammonium chloride but not caprolactam, implicating these regulators in the activation/suppression of *capAB* gene expression.

As *P. jessenii* and CAP02 are distantly related but appear to utilize a similar caprolactam degradation pathway, we also measured the growth and proteome of another closely related *Paenarthorbacter* strain utilizing caprolactam as sole carbon and nitrogen source. *Paenarthrobacter* sp. UW852 was isolated from potato tubers grown in a Wisconsin farmland site that had no obvious prior exposure to caprolactam (45). We found UW852 could utilize caprolactam as a sole carbon and nitrogen source with similar growth rates to CAP02 (Fig. S4A). As UW852 is one of the closest genomic relatives to CAP02 (average nucleotide identity of 97%) (19), we were surprised to initially observe by mass spectrometry proteomics that UW852 upregulated all enzymes in the known caprolactam metabolic pathway except for a hydantoinase (Fig. S4B). However, when the CAP02 genome was used to evaluate the UW852 proteomics results instead of the UW852 genome, homologs to the CapA and CapB proteins were identified in UW852 (Fig. S4C). This could be the result of poor coverage of the critical hydantoinase genes in the published UW852 genome or its caprolactamase being encoded on a plasmid, suggesting a need for further work to uncover subtle differences between CAP02 and UW852.

### Steady-state kinetics of the 6-aminohexanoic acid aminotransferase

With the caprolactam catabolic pathway enzymes putatively identified from proteomics, we sought to validate their activity. We selected CapAB and 6AT for subsequent study as these enzymes appear to be uniquely recruited to the conversion of caprolactam. 6AT was heterologously expressed from a plasmid in *E. coli* and SDS-PAGE confirmed the purified protein had the expected size 46 kDa (Fig. S5A, B). To determine 6AT kinetics, we employed a coupled assay with alanine dehydrogenase (ADH), relying on the production of NADH to track activity. Like the 6-AHA aminotransferase from *P. jessenii* GO3 (*Pj*AT), 6AT was pyruvate-dependent and had a catalytic efficiency (*k_cat_*/*K_M_*) of 0.8 compared to 0.2 for *Pj*AT (Table 1). This confirms a similar metabolic role for 6AT between both bacteria and identifies an additional enzyme with potential for biocatalytic aminotransferase applications.

**Table 1.** Steady-state kinetics parameters for reaction of 6-aminohexanoic acid aminotransferases from *Paenarthrobacter* sp. CAP02 (6AT) and *Pseudomonas jessenii* strain GO3 (*Pj*AT) with 6-aminohexanoic acid. Standard errors are shown for (n = 3) replicates.

| **Enzyme** | ***k<sub>cat</sub>* (s<sup>-1</sup>)** | ***K<sub>M</sub>* (mM)** | ***k<sub>cat</sub>*/*K<sub>M</sub>* (M<sup>-1</sup>s<sup>-1</sup>)** | **Reference** |
|---|---|---|---|---|
| 6AT | 0.71 ± 0.01 | 0.90 ± 0.05 | 7.86E3 | This study |
| *Pj*AT | 0.3 ± 0.1 | 1.54 ± 0.1 | 2E3 | 43 |

### Caprolactamase activity is modulated by bicarbonate and extends to N-methylhydantoin hydrolysis

Prior work on the caprolactamase from *P. jessenii* GO3 introduced important questions about the caprolactamase substrate scope and turnover kinetics, which we sought to explore further. CapAB was heterologously expressed in *E. coli* and expected protein lengths of 75 kDa (CapA) and 64 kDa (CapB) were confirmed by SDS-PAGE (Fig. S5C, D). The CapAB expression vector was bicistronic, retaining the native four-base-pair overlap between the stop codon of *capA* and the start codon of *capB*. Attempts to express CapAB subunits independently resulted in insoluble protein.

To investigate CapAB activity with various substrates, we used NMR to monitor substrate depletion and product formation in real time. First, we assayed CapAB with caprolactam and used ^1^H,^13^C-HSQC to verify the formation of characteristic peaks for 6-AHA (Fig. S6A), consistent with previous literature reports of *Pj*CapAB (18, 40). Then, we used ^1^H NMR to compare caprolactamase reaction rates with and without exogenous bicarbonate in solution. Prior work indicated that bicarbonate was essential for caprolactamase activity (40), and the related enzymes acetone and acetophenone carboxylase form carboxyphosphate as a reaction intermediate via ATP-dependent phosphorylation of bicarbonate (41, 42). The role of bicarbonate in caprolactamase has not yet been fully elucidated.

With 47.5 mM exogenous bicarbonate, CapAB had initial specific activities for ADP and 6-AHA formation of 0.41 ± 0.09 and 0.29 ± 0.02 U/mg (µmol/min/mg protein), respectively, over the first hour of the reaction (Fig. 4A, S7A, Table S2). The product ratio of ADP to 6-AHA was ∼1.4, reflecting ∼30% uncoupling of the two reactions shown in Fig. 1. This roughly matches the 1.2 ratio observed from *Pj*CapAB for reaction with caprolactam in the presence of 50 mM bicarbonate detected via UPLC-MS (40). Reactions without added bicarbonate were carried out in degassed buffer under anaerobic conditions to prevent atmospheric carbon dioxide from equilibrating to bicarbonate in solution. Without added bicarbonate, the enzyme had initial specific activities of about 7.5E-3 ± 1.1E-4 and 1.5E-3 ± 1.1E-4 U/mg for the formation of ADP and 6-AHA, respectively, and an ADP to 6-AHA product ratio of 5.1 (Fig. 4B, S7B). No caprolactam hydrolysis products were observed by ^1^H NMR when ATP or enzyme were omitted from the reaction mixtures (Fig. S6B, S8A–D). These results indicate that bicarbonate facilitates the coupling of ATP hydrolysis to caprolactam hydrolysis, and increases the rate of 6-AHA formation by about 200-fold, while ATPase activity is stimulated about 50-fold. The dramatic drop in 6-AHA formation under the stringent reaction conditions supports the conclusion that bicarbonate is an essential reactant in the caprolactamase reaction (40).

**Figure 4.**
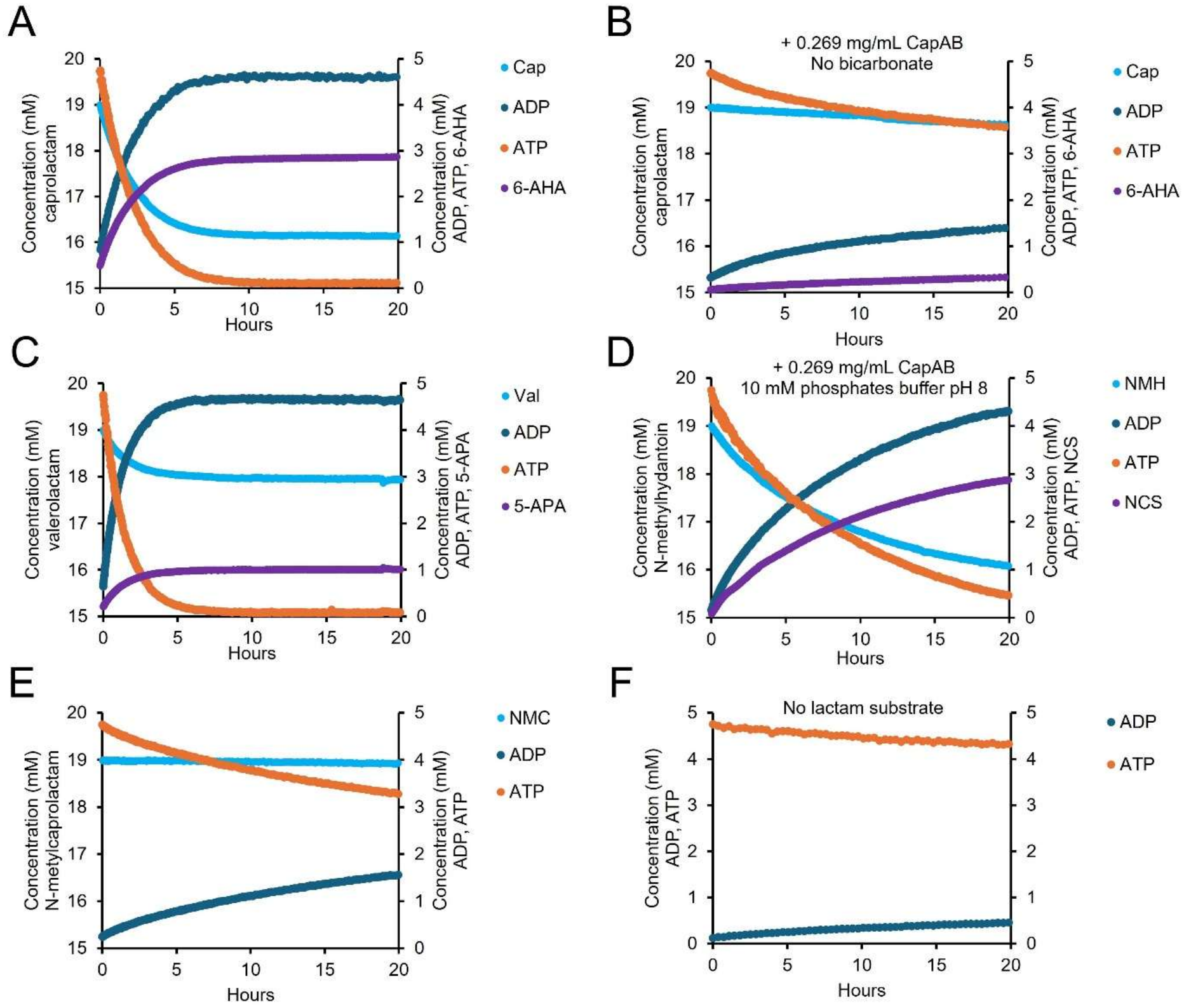
NMR monitoring of CapAB reactions. Changes in concentration for ADP (*dark blue*), ATP (*orange*), lactam substrates (*light blue*) and lactam cleavage products (*purple*) based on ^1^H-NMR peak areas are shown. Lactam cleavage products are 6-aminohexanoic acid (6-AHA), 5-aminopentanoic acid (5-APA), and N-carbamoylsarcosine (NCS). Unless otherwise noted, all assays contained 19 mM lactam substrate, 4.75 mM ATP, 47.5 mM exogenous bicarbonate, 0.0428 mg/mL CapAB, and 2 mM HEPES pH 8. A) Caprolactam (Cap). B) Caprolactam (Cap) without added bicarbonate. C) δ-valerolactam (Val). D) N-methylhydantoin (NMH). E) N-methylcaprolactam (NMC). F) No substrate negative control. Duplicate trials are shown in Figure S8. NMR resonances used to monitor product formation are reported in Materials and Methods.

We also tested the chemically similar substrate δ-valerolactam using ^1^H,^13^C-HSQC, and verified that CapAB reacts with δ-valerolactam by the appearance of resonances characteristic of the product 5-aminopentanoic acid (5-APA, Fig. S6C). The initial specific activities of ADP and 5-APA formation were 0.71 ± 0.06 and 0.16 ± 0.01 U/mg, respectively, with an ADP to 5-APA product ratio of 4.6 (Fig. 4C, S7C). This demonstrates that CapAB is not highly specific for caprolactam hydrolysis, but tolerant of similar lactam substrates.

Caprolactamases belong to the N-methylhydantoinase enzyme family, named after the enzymes that hydrolyze the natural compound N-methylhydantoin during creatine metabolism (61). We identified that N-methylhydantoin is also a substrate for CapAB. The hydrolysis product N-carbamoylsarcosine was confirmed by ^1^H,^13^C-HSQC (Fig. S6D). Since HEPES buffer interfered with the NMR signature for N-carbamoylsarcosine, phosphate buffer was used for this reaction. This reaction gave initial specific activities of ADP and N-carbamoylsarcosine formation of 3.3E-2 ± 1.8E-3 and 1.8E-2 ± 2.5E-4 U/mg, an ADP to N-carbamoylsarcosine product ratio of 1.8 (Fig. 4D, Table S2, Fig. S7D). No N-methylhydantoin hydrolysis products were observed when enzyme was omitted from the reaction mixtures (Fig. S6E, S8E, F). These results link CapAB to a known metabolic function predating the emergence of caprolactam and demonstrate relatively high coupling between ATP and N-methylhydantoin hydrolysis despite slower overall catalytic turnover.

Finally, we used the caprolactam analog N-methylcaprolactam to probe the importance of the secondary amide in CapAB activity. Proposed CapAB mechanisms rely on deprotonation of the secondary amide, so the tertiary amide of N-methylcaprolactam was expected to be non-hydrolysable. As expected, no hydrolysis product for N-methylcaprolactam was observed, however, it stimulated the rate of ATP hydrolysis about two-fold compared to the negative control lacking substrate (Fig. 4E, F, Fig. S6F, S7E, F). Together, these experiments demonstrate the promiscuity of CapAB towards cyclic secondary amide substrates, including the natural metabolite N-methylhydantoin, while the coupling of ATP hydrolysis to amidase activity is modulated by bicarbonate and the specific amide substrates.

### Caprolactamase shows superior steady-state kinetics with caprolactam compared to δ-valerolactam

To characterize steady-state kinetics of CapAB with caprolactam, we used a colorimetric assay relying on the consumption of NADH to report ATPase activity and NMR to estimate lactam turnover. With fixed concentrations of 50 mM bicarbonate and 5 mM ATP, variation of caprolactam concentration gave *k_cat_* of 0.58 ± 4.8E-3 s^-1^ and *K_M_* of 7.30 ± 1.23 µM, with catalytic efficiency *k_cat_*/*K_M_* = 7.99E4 M^-1^s^-1^ (Table 2). The reactions with δ-valerolactam gave a slower *k_cat_* (0.31 ± 0.07 s^-1^) and higher *K_M_* (40.9 ± 17.6 µM), leading to a decreased *k_cat_*/*K_M_* = 7.67E3 M^-1^s^-1^. Thus, caprolactam was the preferred lactam substrate for CapAB. Using the pyruvate kinase/lactate dehydrogenase coupled assay, CapAB was tested on additional substrates N-methylhydantoin, N-methylcaprolactam, hydantoin, allantoin, and 5-oxoproline, and weak ATPase activity above control level was only observed with N-methylhydantoin and N-methylcaprolactam (Fig. S9). Although product formation from N-methylhydantoin was readily detected by NMR, the low activity precluded a fuller kinetic study of this natural product. In conclusion, CapAB is most active on caprolactam compared to the other substrates tested in this study, though newly discovered activities demonstrate substrate promiscuity and a potential ancestral function.

**Table 2.** *S*teady-state kinetics parameters for CapAB reactions with lactam substrates. *k_cat_* values were adjusted for the molar ratios of ATP-to-lactam turnover observed via NMR. Standard errors are shown for (n = 3) replicates.

| **Substrate** | ***k<sub>cat</sub>* (s<sup>-1</sup>)** | ***K<sub>M</sub>* (μM)** | ***k<sub>cat</sub>*/*K<sub>M</sub>* (M<sup>-1</sup>s<sup>-1</sup>)** |
|---|---|---|---|
| Caprolactam | 0.58 ± 4.8E-3 | 7.3 ± 1.2 | 7.99E4 |
| δ-valerolactam | 0.31 ± 0.07 | 40.9 ± 17.6 | 7.67E3 |

### Bioinformatics reveal a broad phylogenetic distribution of over one-thousand putative caprolactamases

With the discovery of a second caprolactamase, we used sequence analyses to identify uncharacterized putative caprolactamases from public genomic data, which may indicate how widespread caprolactam metabolism is in nature and provide insights into the evolution of functionally diverse hydantoinases. As of August 2025, the NCBI GenBank database had 889 (CapA-like) and 815 (CapB-like) proteins annotated as “caprolactamase” (46). However, it is unclear whether criteria beyond sequence homology with *Pj*CapAB were used to assign these annotations. Both known caprolactamases from *P. jessenii* and CAP02 are bicistronic, with the *PjcapAB* genes being separated by 36 nucleotides (18) and the CAP02 *capAB* genes overlapping by 4 nucleotides. Thus, precise annotation of a heterodimeric caprolactamase should include filtering of genes arranged in a bicistron. Structural alignments can further enhance caprolactamase assignment. The crystal structure of *Pj*CapAB (PDB 6YRA) includes ATP-binding residues (D11-D295 in *Pj*CapA) and zinc-binding motifs (D41-H99-D102-H124 in *Pj*CapB) (40). Homologous residues D8-D293 (CapA) and D40-H97-D100-H122 (CapB) are observed in the AlphaFold 3 (47) model of CapAB (Fig. S10); inclusion of these conserved active site residues can further filter annotation criteria.

To more deeply explore the phylogenetic distribution of potential caprolactamases, we developed a Python script to identify new examples based on homology and bicistronic criteria. In overview, this pipeline includes the following steps: 1) pHMMER analyses of hydantoinase FASTA sequences from InterPro (48) to identify CapA and CapB homologs; 2) selection of CapA and CapB subunits found in the same taxonomic identifier (taxID); and 3) evaluation of GenBank genome assemblies for proximity of the *capA* and *capB* genes.

FASTA sequences for hydantoinase A (IPR002821; 46,531 sequences) and hydantoinase B (IPR003692; 39,946 sequences) domains were downloaded, which included the *Pj*CapA and *Pj*CapB sequences; the CapA and CapB sequences from CAP02 were manually added to complete this dataset. When this dataset was analyzed by pHMMER using the CapA and CapB sequences as queries (49), the corresponding subunits from *P. jessenii* were identified with E-values of 1.8×10^-120^ and 7.3×10^-62^, respectively. When the *Pj*CapA and *Pj*CapB sequences were used as pHMMER queries, the CAP02 subunits were identified with E-values of 2.2×10^-120^ and 5.6×10^-62^, respectively. Recovered sequences with greater pHMMER E-values relative to the respective subunits *Pj*CapAB or CapAB than these two caprolactamases had relative to each other were designated as belonging to the “in-group.”

This first filtering step placed 3,827 sequences into the CapA in-group, while 8,272 sequences were placed into the CapB in-group (Fig. 5A). For the second step, in-group sequences for CapA and CapB present in a single taxID were selected and designated as belonging to a “shared taxID.” This filtering step yielded 3,519 sequences for CapA and 6,172 sequences for CapB; proteins that did not have a match were designated as belonging to a “unique taxID.” For the third step, sequences were sorted based on separation between stop and start codons of 211 nucleotides (nt) or less, and these sequences were designated as “bicistronic.” The 211 nt cutoff was a liberal estimate guided by the average intergenic distance between 100–200 nt for bicistrons from other organisms (50, 51). Fig. 5B shows the distribution of intergenic distances for genes separated by less than 211 nt. Gene pairs that met matching criteria (i.e., both subunit genes belonged to the same contig and same genomic DNA strand) but had an intergenic distance greater than 211 nt were designated as “monocistronic same strand,” while genes that did not meet matching criteria were designated as “no pair.”

**Figure 5.**
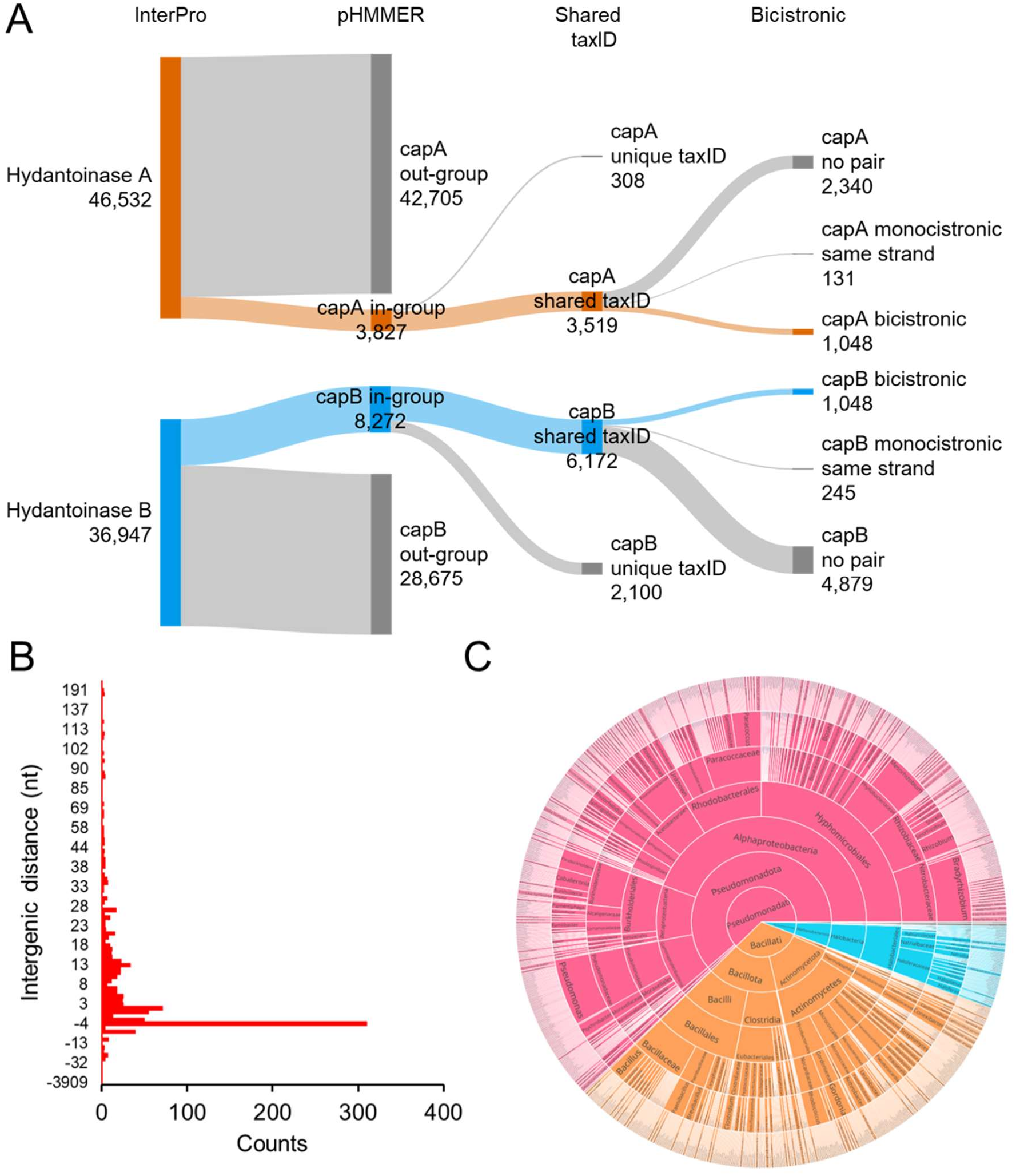
Bioinformatic filtering to improve recognition of putative caprolactamases. A) Sankey diagram of the filtering process and number of sequences meeting specified criteria during each step. Hydantoinase A sequences used for each filtering step are shown in orange while hydantoinase B sequences are shown in light blue. B) Histogram of intergenic distances between hydantoinase A and B genes after the final filtering step of the pipeline. Counts are shown for the number of bicistronic arrangements (*x*-axis) with corresponding intergenic distances (*y*-axis). Negative values indicate overlapping genes. C) Sunburst plot of taxa containing putative caprolactamases. Counts (thickness of slices in outermost layer) represent the frequency of taxID occurrence across all 1,051 predicted caprolactamases. Proteins belonging to the *Pseudomonadoti* kingdom are shown in pink, *Bacillati* kingdom shown in orange, *Methanobacteriati* shown in light blue, Unknown kingdom shown in gray, a thin sliver between *Pseudomonadoti* and *Methanobacteriati*.

A total of 1,051 protein pairs met criteria for homology matching and intergenic distance, including 1,048 sequences from both hydantoinase A and B (Fig. 5A). These pairs matched only 165 of 889 CapA sequences and 163 of 815 CapB sequences annotated in GenBank, reflecting the increased stringency of our caprolactamase assignment criteria. Roughly 30% of the predicted caprolactamase gene pairs had a 4-nt overlap, as observed for the CAP02 *capAB* genes (Fig. 5B). These overlaps likely reflect conserved translational coupling (52), and perhaps horizontal transfer of genetic information. The full list of putative caprolactamases is provided in Table S3, and taxonomic distributions are provided in Table S4.

The putative caprolactamases were identified in a diverse range of prokaryotes from 860 unique taxIDs (Fig. 5C), mainly in the *Pseudomonadati* and *Bacillati* kingdoms (654 and 337 predicted caprolactamases, respectively, including *P. jessenii* and CAP02). Of the three bacterial phyla already containing known caprolactam degraders, *Pseudomonadota* contained 643 predicted caprolactamases, *Bacillota* contained 172, and *Actinomycetota* contained 156. Four new bacterial phyla were identified to contain putative caprolactamases: *Thermomicrobiota* and *Thermodesulfobacteriota* from the *Pseudomonadati*; and *Chloroflexota* and *Cyanobacteriota* from the *Bacillati*. The genus that contained the most predicted caprolactamases was *Bradyrhizobium* with 55, followed by *Pseudomonas* with 54, and *Mesorhizobium* with 37. Surprisingly, neither *Bradyrhizobium* nor *Mesorhizobium* have been previously associated with caprolactam degradation. An additional 57 putative caprolactamases were identified from the archaeal kingdom *Methanobacteriati*, suggesting an archaeal capacity for caprolactam degradation. Another 3 counts belonged to Unknown kingdoms because their taxonomic information was improperly catalogued in GenBank (2 counts from “bacterium YEK0313,” 1 count from “delta proteobacterium NaphS2”), however, they appeared to belong to *Pseudomonadati*.

To our knowledge, 40 caprolactam-degrading bacteria from 27 unique taxIDs have been identified at the species or strain level (Table 3). Of these 27, our pipeline identified four caprolactam degraders that harbor putative caprolactamases, including *P. jessenii*, CAP02, *Paracoccus versutus*, and the “nylon-eating bacterium” *Paenarthrobacter ureafaciens*. The overlap between predicted caprolactamases and reported caprolactam degraders is a validation of the discovery potential of this pipeline. Like CAP02 and *P. jessenii*, only one CapAB was identified in *P. ureafaciens*, however, four caprolactamases were predicted for *P. versutus*. Our difficulty in identifying the *capAB* genes in UW852, likely due to incomplete genomic information, offers a rationale for why *capAB* genes have not been identified in some taxa associated with caprolactam degradation. Moreover, the longer caprolactam metabolic pathway shown in Fig. 3B has been identified only in *P. jessenii*, CAP02, and UW852. Due to redundancy of the contributions of most genes along this pathway to central metabolic pathways, assignments in other organisms would require additional organism-specific experimental work.

**Table 3.** List of literature-reported caprolactam degraders identified at the species or strain level.

| Phylum | Organism(s) | taxID | Reference |
|---|---|---|---|
| *Actinomycetota* | *Paenarthrobacter* sp. CAP02 | 3158144 | 19, this study |
| *Pseudomonadota* | *Pseudomonas jessenii* GO3 | 77298 | 18 |
| *Actinomycetota* | *Paenarthrobacter* sp. UW852 | 2951989 | This study |
| *Actinomycetota* | *Paenarthrobacter ureafaciens* KI72 | 37931 | 20 |
| *Pseudomonadota* | *Pseudomonas putida* SJ3 | 1388760 / 303 | 21 |
| *Actinomycetota*,<br>*Actinomycetota*,<br>*Actinomycetota* | *Arthrobacter* sp. BS2,<br>*Gulosibacter* sp. BS38,<br>*Brevibacterium epidermidis* BS3 | 1146927<br>1146929<br>1146928 / 1698 | 22, 23 |
| *Actinomycetota,*<br>*Actinomycetota,*<br>*Bacillota,*<br>*Pseudomonadota* | *Arthrobacter citreus*,<br>*Rhodococcus rhodochrous*,<br>*Bacillus sphaericus,*<br>*Alcaligenes faecalis* | 1670<br>1829<br>1421<br>511 | 24 |
| *Pseudomonadota* | *Alcaligenes faecalis* G | 511 | 25 |
| *Pseudomonadota* | *Pseudomonas mosselii* SJ10 | 1388763 | 26 |
| *Bacillota* | *Bacillus cereus* YH-10 | 1396 | 27 |
| *Pseudomonadota* | *Acinetobacter calcoaceticus* | 471 | 28 |
| *Pseudomonadota* | *Paracoccus versutus* MDC-3 | 34007 | 29 |
| *Pseudomonadota* | *Pseudomonas putida* BS394 | 303 | 30 |
| *Pseudomonadota* | *Pseudomonas aeruginosa* MCM B-408 | 287 | 31 |
| *Pseudomonadota* | *Pseudomonas aeruginosa* MCM B-407 | 287 | 32 |
| *Pseudomonadota,*<br>*Pseudomonadota,*<br>*Pseudomonadota,*<br>*Pseudomonadota,*<br>*Bacillota,*<br>*Actinomycetota* | *Pseudomonas ovalis* IAM 1002,<br>*Pseudomonas aeruginosa* Y-1, Y-2, Y-3, Y-4, Y-5,<br>*Pseudomonas desmolytica* W-1,<br>*Achromobacter cycloclastes* W-2,<br>*Corynebacterium aurantiacum* B-1, B-2, B-3,<br>*Corynebacterium roseum* R | 303<br>287<br>80866<br>223<br>1833<br>43767 | 33, 34 |
| *Actinomycetota* | *Gulosibacter* sp. BS4 | 1761463 | 35 |
| *Pseudomonadota* | *Pseudomonas putida* Ch2 | 303 | 36 |
| *Pseudomonadota* | *Pseudomonas fluorescens* | 294 | 37 |
| *Bacillota,*<br>*Bacillota* | Four strains of *Bacillus subtilis*,<br>*Bacillus pumilis* | 1423<br>1408 | 38 |

### Phylogenetic analysis indicates diverse caprolactamase origins

To evaluate the evolutionary relationships and active site conservation between caprolactamases and other hydantoinases, we created amino acid sequence alignments and protein phylogenetic trees containing both validated caprolactamases, select pipeline-predicted caprolactamases (i.e., from caprolactam degraders *P. versutus* and *P. ureafaciens*, the archaeon *Halapricum desulfuricans*, a single peptide CapAB from *Chelatococcus reniformis*, a previously reported putative caprolactamase from *Pseudomonas putida*, and a putative 2-oxoindoleacetate amidohydrolase from *Aromatoleum aromaticum*), a putative N-methylhydantoinase, a 5-substituted hydantoinase, eukaryotic 5-oxoprolinases, and ketone carboxylases (Table S5) (18, 42, 53–61). The validated or putative reactions catalyzed by each of these enzymes are provided in Fig. S11. Key active site residues were conserved across these sequences except for two CapB homologs, acetone carboxylase subunit XaAca (D43E) and putative caprolactamase/2-oxoindoleacetate amidohydrolase AaHyuB (H100Q) (Fig. S12).

Phylogenetic trees showed that for both protein subunits, the selected N-methylhydantoinase/5-substituted hydantoinase, ketone carboxylases, and 5-oxoprolinases diverged into single clades, while caprolactamases formed multiple clades (Fig. 6). Both subunits from the putative caprolactamase of the archaeon *H. desulfuricans* were most closely related to the 5-oxoprolinases and N-methylhydantoinase/5-substituted hydantoinase, while the remaining caprolactamases were most closely related to other caprolactamases. Caprolactamases from CAP02, *P. ureafaciens*, and *C. reniformis* formed a distinct clade, while caprolactamases from *P. jessenii*, *P. versutus*, and *P. putida* formed a separate clade with the putative 2-oxoindoleacetate hydrolase from *A. aromaticum* as the basal member. For the CapA homologs, the clade containing *Pj*CapA shared a more recent common ancestor with the 5-oxoprolinases, N-methylhydantoinase/5-substituted hydantoinase, and *H. desulfuricans* caprolactamase than it did with the clade containing the CAP02 CapA. However, for the CapB homologs, the clades containing the CAP02 CapB and *Pj*CapB were more closely related to each other than to enzymes with distinct functions, though their divergence still occurred earlier than the divergence of functionally distinct enzymes like the N-methylhydantoinase/5-substituted hydantoinase and 5-oxoprolinases. These results indicate that caprolactamases are phylogenetically diverse, likely descending from functionally distinct CapAB ancestors and forming paraphyletic groups excluding related enzymes like ketone carboxylase and 5-oxoprolinase.

**Figure 6.**
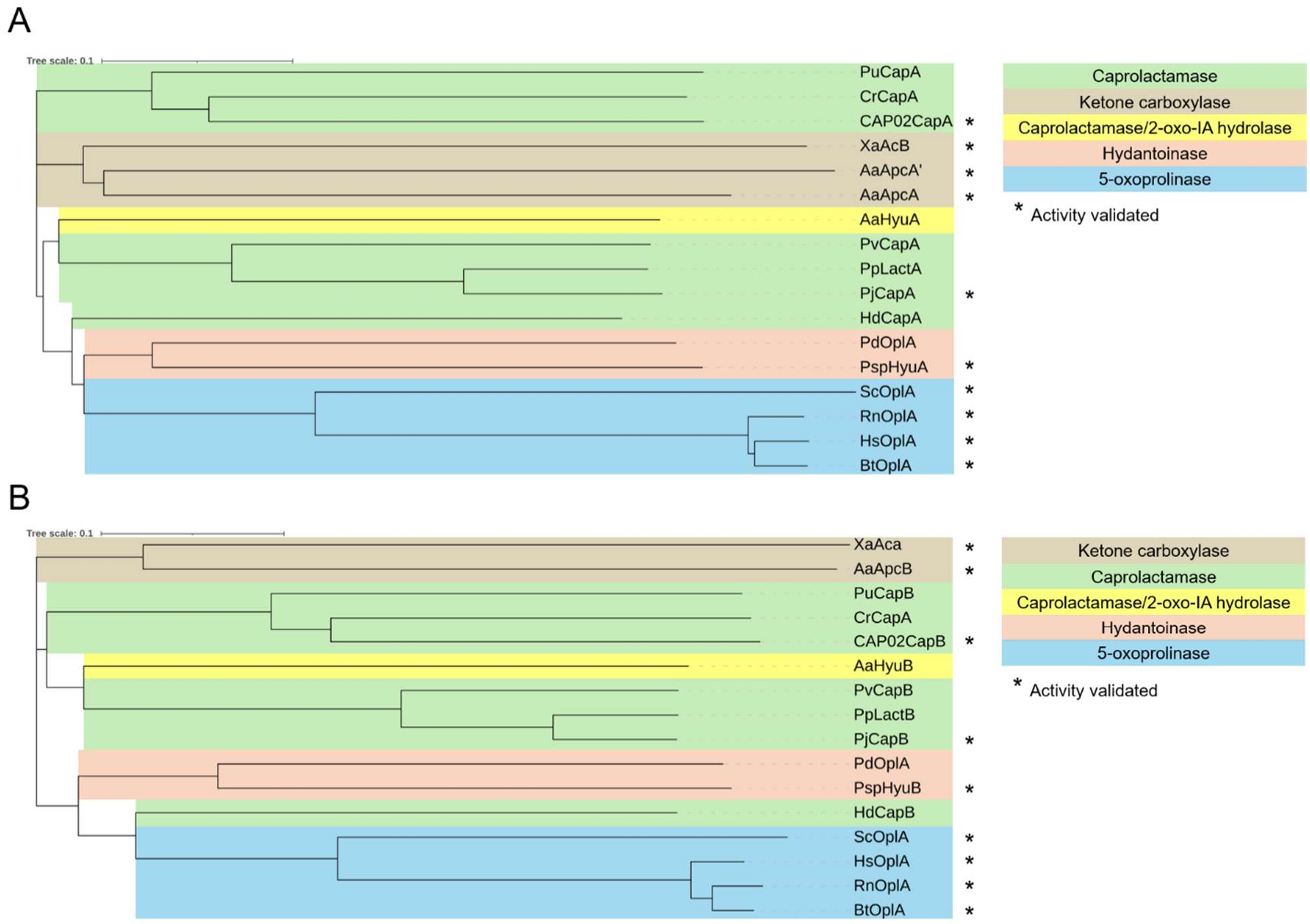
Phylogenetic trees of hydantoinase-like enzymes. Putative or confirmed enzymatic activities of these sequences include caprolactamase (*green*), caprolactamase/2-oxoindoleacetate hydrolase (2-oxo-IA, *yellow*), hydantoinase (N-methylhydantoinase/5-substituted hydantoinase) (*orange*), 5-oxoprolinase (*blue*), and ketone carboxylase (*brown*). Experimentally validated protein sequences are indicated with an asterisk. Descriptions of each sequence are provided in Table S5. A) Phylogenetic tree of CapA and its homologs. B) Phylogenetic tree of CapB and its homologs.

## DISCUSSION

### Caprolactamases are likely to be abundant in nature and may descend from functionally diverse enzymes

Caprolactam was only introduced into the biosphere in recent decades, however, it is thought to be readily biodegradable, pointing to the existence of enzymes and metabolic pathways that naturally performed similar chemistry prior to industrial caprolactam production. Our work identified the caprolactamase enzymes and the established caprolactam biodegradation pathway as conserved metabolic machinery that may explain the reported biodegradability of caprolactam. We discovered the previously characterized caprolactam metabolic pathway from *P. jessenii* in evolutionarily distant bacteria, *Paenarthrobacter* sp. CAP02 and *Paenarthrobacter* sp. UW852, demonstrating the conservation of this pathway across bacterial kingdoms. Furthermore, our bioinformatic analyses identified over 1,000 putative caprolactamases from diverse prokaryotes, indicating an abundance of these enzymes in nature.

The function of these enzymes and pathway prior to anthropogenic caprolactam production remains an open question. Caprolactam-degrading organisms are also known to degrade γ-butyrolactam (33), δ-valerolactam (60), caprylolactam, and enantholactam (22), which could reflect an inherent substrate/metabolic promiscuity in certain enzymes/microbes that allows caprolactam biodegradation. This is supported by our finding that CapAB hydrolyzed δ-valerolactam in addition to caprolactam. Ultimately, our finding that CapAB can hydrolyze N-methylhydantoin provides a metabolic function that predates anthropogenic caprolactam and may have contributed to the genesis of caprolactam biodegradation. To our knowledge, there has not been a full-length sequence published for an experimentally validated ATP-dependent N-methylhydantoinase, and N-methylhydantoinase annotations can be traced back to the partial sequence of the N-methylhydantoinase from *P. putida* 77 (61). Since N-methylhydantoinases share substantial sequence similarity with 5-oxoprolinases, the two enzymatic functions are often grouped together during annotation (40, 62). However, our CapAB study and earlier work on *Pj*CapAB found no 5-oxoprolinase activity (40), and our phylogenetic analyses revealed a later divergence of 5-oxoprolinases compared to caprolactamases. The 5-oxoprolinases in this study belong to eukaryotes; prokaryotic 5-oxoprolinases do not share sequence similarity with their eukaryotic counterparts nor caprolactamases (63). Thus, eukaryotic 5-oxoprolinases are likely to be a more recently evolved and specialized branch of hydantoinases, while caprolactamases may evolve from diverse prokaryotic hydantoinases including N-methylhydantoinases.

Our observation of low CapAB activity on N-methylhydantoin compared to caprolactam obfuscates this candidate natural function of caprolactamases. However, some hydantoinases have been associated with the degradation of auxin plant hormones (42, 64), which could explain the surprising abundance of predicted caprolactamases from plant-associated rhizobial bacteria. Indeed, a putative 2-oxoindoleacetate amidohydrolase (58) was also a predicted caprolactamase from our bioinformatic pipeline. Many caprolactam-degrading bacteria have been isolated from soil (18, 19, 45), which allows broad dispersion passive (rainfall, hitchhiking) or non-passive (motility) factors (65). The surprising abundance of predicted caprolactamases in *Bradyrhizobium* and *Mesorhizobium* could reflect a role of caprolactamases in degrading plant metabolites and coincidence with caprolactam degradation. Furthermore, plant uptake of caprolactam has been reported, which could also contribute to the association of caprolactam metabolism with rhizobial bacteria in caprolactam-contaminated soil (15–17).

Caprolactam rings are also found in natural products like N-acyl-cyclolysine signaling molecules in *Bacterioides* (66), bengamides in marine sponges and myxobacteria (67), and *ent*-caprolactin C from marine bacterium *Aquimarina* sp. MC085 (68), indicating a potential ecological role for caprolactamases in modulating chemical signals, defense compounds, or cycling organic carbon and nitrogen. Given that the phylogenetic divergence of caprolactamase clades occurred early, it is plausible that ancestors of different caprolactamase clades may have been functionally diverse beyond reaction with N-methyhydantoin. Ultimately, future studies of caprolactamases are needed to investigate their natural functions and compare evolutionary relationships to functional abilities.

Another hypothesis for the emergence of caprolactam biodegradation is rapid adaptive evolution in response to anthropogenic pollution. Many caprolactam degraders have been isolated from caprolactam- or nylon-oligomer-contaminated wastewater or soil where they may have accumulated mutations in their endogenous hydantoinases to permit caprolactam utilization (20, 22, 23, 25–28, 31–35). Moreover, plasmids are known to encode enzymes involved in caprolactam and nylon oligomer degradation (20, 30, 31, 69), and these plasmids may be transferred to other bacteria. However, the phylogenetic divergence of caprolactamases suggests that many of these enzymes evolved independently over millennia and did not arise from horizontal gene transfer of one or more recently evolved enzymes. While some hydantoinases may have undergone adaptive evolution to more effectively degrade caprolactam, this work indicates that the primary explanation for the emergence of caprolactam biodegradation is a widespread distribution of diverse hydantoinases that are naturally promiscuous towards caprolactam.

### *Panearthrobacter* spp. demonstrate impressive tolerance and metabolic flexibility towards caprolactam and other nylon 6 associated chemicals

CAP02 was able to use either caprolactam or 6-AHA as the sole source of carbon and nitrogen. Compared to *P. jessenii*, CAP02 demonstrated a higher caprolactam tolerance and grew on caprolactam concentrations up to ∼300 mM while *P. jessenii* did not grow above ∼40 mM. However, CAP02 had a slower maximum specific growth rate (μ_max_) at permissible caprolactam concentrations (i.e., highest observed μ_max_ = 0.10 h^-1^ at 44 mM for CAP02 versus 0.37 h^-1^ at 4 mM for *P. jessenii*). Interestingly, *P. jessenii* did not grow using 6-AHA, while CAP02 demonstrated remarkable capability for growth on 6-AHA with relatively high μ_max_ up to ∼400 mM. This metabolic flexibility extended to nylon 6 degradation products containing a mixture of 6-AHA and oligomers, which is promising for industrial applications.

Like CAP02, UW852 showed greater caprolactam tolerance than *P. jessenii*. While no CapAB homolog was identified from mass spectrometry proteomics using the UW852 genome, one was discovered by mapping the UW852 proteome to the CAP02 genome, indicating potential conservation of this enzyme in *Paenarthrobacter* that could be uncovered through more rigorous sequencing. *P. ureafaciens* was identified by our bioinformatic pipeline as containing a putative caprolactamase, and it is also reported to degrade various nylon oligomers (20). Thus, *Paenarthrobacter* bacteria appear to be well equipped to metabolize caprolactam, i.e., via conservation of CapAB homologs, in addition to other nylon 6 associated chemicals like 6-AHA and oligomers, possibly via conservation of enzymes like 6AT and NylABC.

### Lactam and ATP hydrolysis were decoupled by substrate analogs and omitting bicarbonate

We employed NMR to monitor substrate hydrolysis and product formation in real time. Addition of bicarbonate enhanced both ATP and caprolactam hydrolysis, supporting to the earlier conclusion that bicarbonate is required for caprolactamase activity (40). In anaerobic conditions expected to eliminate (or greatly reduce) bicarbonate equilibration from CO_2_, the rates of formation 6-AHA and ADP detected by NMR were reduced around 200- and 50-fold, respectively.

The uncoupling of ATP hydrolysis was sensitive to substrates or analogs and bicarbonate. Caprolactam was the best substrate for CapAB, as indicated by the *k*_cat_/*K*_M_ values determined by NMR and colorimetric methods. Compared to caprolactam, CapAB had 9-fold and 2-fold higher uncoupling of ATP use with the less favorable hydrolysable substrates δ-valerolactam and N-methylhydantoin, respectively. The non-reactive analog N-methylcaprolactam also caused a ∼5-fold higher rate of ATP consumption compared to trials with caprolactam lacking bicarbonate, while omitting bicarbonate from reactions with caprolactam increased uncoupling by about 10-fold. These results support the importance of bicarbonate and lactam substrates in coupling ATP consumption to lactam hydrolysis.

The lack of N-methylcaprolactam hydrolysis by CapAB indicates deprotonation or tautomerization of caprolactam to form caprolactamate or caprolactim is part of the reaction mechanism (Fig. 1). Moreover, related enzymes like acetone and acetophenone carboxylases use carboxyphosphate as an activated intermediate for subsequent carboxylation (41, 42). The identity of an enzyme base or other active site features that orient the reactants has not yet been determined.

### *Paenarthrobacter* strains and enzymes are potentially useful for industrial applications

The tolerance and metabolic flexibility of *Paenarthrobacter* spp. like CAP02 has promise for bioremediation or bioconversion of pre- and post-consumer waste streams containing caprolactam and other byproducts of nylon manufacturing.

Hydantoinases are used to synthesize optically pure amino acids (70), and *Pj*CapAB was recently incorporated in a bioprocess to convert caprolactam to hexanemethylenediamine (71). Table S3 provides a catalog of diverse CapAB-like enzymes that could potentially support reactivity with other compounds related to caprolactam.

PLP-dependent omega-transaminases like *Pj*AT and 6AT are used in pharmaceutical synthesis, and *Pj*AT has been computationally redesigned to synthesize bulky amines for pharmaceutical applications (72). Aminotransferases can also be used to synthesize nylon monomers, i.e., caprolactam, adipic acid, and hexanemethylenediamine, from precursor chemicals or renewable feedstocks (73–76). Discovery of aminotransferases from organisms that have alternative CapAB-like enzymes could expand these biocatalytic applications.

### Bioinformatic prediction is useful for caprolactamase discovery

The bioinformatic analyses reported in this this study give a foundation for exploration of caprolactamases. Studies of known caprolactam-degrading bacteria like *P. versutus* and *P. ureafaciens* and additional bacteria newly identified from bioinformatics can focus experimental validation of publicly available genomic data. Further evaluation of various natural substrates like N-methylhydantoin, 2-oxoindoleacetate, and N-acyl-cyclolysines can provide important insights into natural function(s) and elucidate the evolutionary trajectory the different caprolactamase clades. Overall, this study shows that caprolactam metabolism is a broadly conserved capability in prokaryotes afforded by diverse, promiscuous ATP-dependent hydantoinases.

## MATERIALS AND METHODS

### Growth of *Paenarthrobacter* sp. CAP02 and UW852

*Paenarthrobacter* sp. CAP02 and UW852 were inoculated from glycerol stocks into lysogeny broth (LB) and shaken at 220 rpm at 30°C for growth experiments and mass spectrometry proteomics. After overnight growth in LB, cells were washed three times via centrifugation and resuspension in fresh filter-sterilized minimal medium (0.7 g of KH_2_PO_4_, 0.7 g of K_2_HPO4, 0.7 g of MgSO_4_·7H_2_O, 0.002 g of FeSO_4_·7H_2_O, 0.002 g of ZnSO_4_·7H2O, and 0.001 g of MnSO_4_·H_2_O per 1 L in deionized water), then inoculated into minimal medium precultures with 5 mg/mL caprolactam (Thermo Scientific) or 6-aminohexanoic acid (BeanTown Chemical) to a final OD600 of about 0.05. When OD600 reached about 0.6 (after ∼40 hours), cells were washed three times in minimal medium and inoculated into fresh cultures. Specific growth rates were calculated using equation 1:

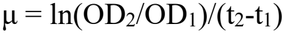

where OD_1_ is the culture OD600 at the first time point, t_1_, and OD_2_ is the culture OD600 at the second time point, t_2_.

To produce the substrate for growth on nylon degradation products, ∼40% w/v nylon 6 (GoodFellow) was reacted in 37% HCl with stirring for 72 hours in a sealed container in a 100°C sand bath. The resulting solution was diluted 1:4 in deionized water, autoclaved (121°C 17 psi 1 hour), neutralized with 10M NaOH, diluted 1:10 in deionized water to precipitate undegraded nylon 6, filtered through 0.22 micron PVDF, then frozen and freeze vacuumed to dryness. NMR confirmed the nylon hydrolysis products did not contain caprolactam but did contain 6-AHA and possibly nylon oligomers including cyclic dimer (Fig. S1B).

### Mass spectrometry proteomics

Cells were grown as described above and cultured with either 5 mg/mL caprolactam, 5 mg/mL 6-aminohexanoic acid, or the combination of 2 mg/mL glucose and 0.67 mg/mL ammonium chloride as the sole carbon and nitrogen sources. Once cells reached an OD600 > 0.6, cells were lysed by heating at 95°C for 5 minutes and sonicating in 10% sodium dodecyl sulfate and 100 mM dithiothreitol in deionized water. Proteins were isolated using a methanol-chloroform extraction and degraded with trypsin. Protein fragments were analyzed via nanoLC-MS/MS using the Agilent 1100 nanoflow system (Agilent) connected to hybrid linear ion trap-orbitrap mass spectrometer (LTQ-Orbitrap Elite, Thermo Fisher) equipped with an EASY-Spray electrospray source. Fragments were mapped to reference genomes using Proteome Discoverer (v3.1). Volcano plots were generated in Scaffold Viewer (v5.3.3) using *t*-test, *p*-value < 0.05 significance level with Benjamini-Hochberg test correction for statistical analysis. Statistical analyses between more than two conditions were performed with ANOVA, *p*-value < 0.05 significance level.

### Enzyme expression and purification

Caprolactamase and 6-aminohexanoic acid aminotransferase genes from *Paenarthrobacter* sp. CAP02 were cloned into pVP67k *Escherichia coli* expression vectors (77) at GeneWiz and transformed into *E. coli* BL21-AI (Thermo Fisher) via heat shock. Expression vectors for the caprolactamase and aminotransferase are shown in Figure S5. Gene sequences inserted into the pVP67k multiple cloning sites are also described below. Successful clones were grown in auto-induction medium (78) for 24 hours at either 37 C with shaking at 220 rpm (aminotransferase) or 14°C with shaking at 150 rpm (caprolactamase). Cells were lysed via sonication, and proteins were purified via Ni-NTA affinity chromatography. Chromatography fractions were analyzed via SDS-PAGE and purified proteins were pooled. Proteins were concentrated using 35 kDa cutoff centrifuge filters, buffer exchanged using PD-10 columns (Cytiva) into 10 mM MgCl_2_, 10% glycerol, 10 mM HEPES, pH 8.0, and protein concentrations were measured via NanoDrop and Bradford assay. Purified proteins were flash frozen and stored at -80°C.

Caprolactamase gene sequence for expression vector:

5’-GTGGCATACCGTATTAGTGTAGACACTGGTGGCACATTCACCGATGTGGTGATTACAGACCACGATGGCACGATCCACATTGGAAAGGCCCTGACGACGTACTTGCGTGCCTTTGACGGGATTGCTCAGGCGATTGAGCAAGTTGCAACTGAGCTTGGCGTAAGTACGAGTGCCCTGTTGGCAGATGCGTCGCATTTCGCCTATGGTACCACACGCTCGACAAACGCTATTGTGGAACACAAGACTGCTCGCACAGCCTTTTTGACAACGGCCGGGTTCCCTGATACCTTGCTGCTTCGCGAGGGAGGCAAGTTGGGAGGAGCGTTTTCTCAGCGTGAATTTTCTGCTCCATATGTTCCCCGCTACCTGACCTTCGAGATTGACGAACGCATTGATAGCTCCGGCGAAGTCTTTTCACCTTTGGATGAAGCCTCCGTCCTTCGCGCCATCGATCAATGTCGCATTCACTCAGTGGACGCTGTTGGGGTCAGCTTATTATGGTCGACGGTTAACGGTGAGAATGAACTGCGTGTAGGCGAACTGCTTGATGAGCACTTGCCTGGGATCCCTTACACTTTGAGTCATCAATTAAACCCCGTCCTGCGCGAATATCGCCGCTCCTCTTCCACAGTGATCGACGCATCTTTAAAACCCCTGATGCAGAGTTTCCTTGGAGAGCTTTCCGACGATTTGCGCGCGCACGGGTTCGCTGGTAAGCTTTTGATCAGCACATCGTTTGGAGGGTCCTGGCCTGTCGATAAAATGATCGAGCGCCCTATTTATAGCGTAGGTTCGGGACCATCAATGGCGCCACTGACCGCCCTGCAGGCCGGAATCAACACCCTTAAGGATGCGGAACCTAATCTTTTAGTCTGTGACACCGGAGGAACTACTTTCGACGCTGGCTTAATCAGCAACGGTAATATTCATTATTCGGCAGATACCTGGCTGGGACAGAAATGGACTGGTCATATTACAGGCACCAAGTCAGTAGACGTGCGCAGTATTGGTGCGGGCGGGGGATCTATCATCTCGGTTGACGGAGGGGGCTTGGTGCGCGTTGGCCCGGAGTCGGCCGGCGCGGATCCCGGGCCTGCCTGCTACGGACGCGGCGGGACGTTACCAACTATCACTGATGCGGCTTTGGTGCTTGGGTACTTTGACCCCCATGGTTTTATCGGGGGGAAACTTCGCTTGGACGTGCCTGCTGCTCGTGAGGCACTGCGTCCAGTGGCGGAACGCCTGGGAGTTAGCATCGAGCAAGCAGCTCGCGGGGCTCTGATCTTAGCCTCTCAAAACATTGTGTCTGCAGTGCGTGAAATGACGGTAAGCCAGGGCATCGACCCACGCGAGTTGAGCATCGTGGCAGGTGGAGGGGCTTCAGGCGTCAATATCATTCAGATTGCGCGTGAGCTGGGCGTACAGCAGGTAGTACTGCCAATGACTGCTGGCGCCCTGTCTGCGGCTGGTGCCCTTAACGCGGACATCATCTCGGATTTCACCGTATCGAGCTTTGCTTCATCGCGCGACTTCGACATTGAATCCGTCAACCGCGCGCTTGCAGCGGTGGAGGCGCAGGCTGATGCGTTCATCGAGGACATTGCAAGCTTAGAGCCCGTCACTGTCCGTAAATCTTTGTCAGTGGATGCGCGTTATCCGGGTCAGGTGTGGGAGCTTGAAACACCTTTACCCGGCCTGCGCATTGAGTCTCATAATGACGTTCAGGCGTTAAATCAGGAGTTCCACCGTCAACACTTACGTGTGTTTGCAGTTAATGACCCAGCAGAACAGATCGAATGTTTGGTTTGGAAGATGCGCGTCACTGCCGTGTTGGACAAACCTTCTGTGCCTGTTAAAAAGGGAGATGGCCGTCCTGCCGAGCCGGTCCGTCACCGTACTGTTCTTTTTGCGGCCGCCGACGTCCCCGAGACCCCGGTCTATCAGGGAGAGTCCCTTGAGGCAGGCACTACGGTCTTTGGTCCTGCAATCATCTTTTTGGCGACCACGACTCTGGTAGTGGATCCCGGAGCCACCGTATTCGTGGCCACGTCGGGGGACTTTATTATTGATGCTGGAACCAACGATCAGGCGGCGGAGTTAGTTGCCGCGGAAGAGGCTCACGCATGAAAACTGATCCAATTTTAATGGCTGTTATTTCTAACCGCTTCGACAGTATTGTACGCGAAATGGAAAATACTCTGCTTCGCACCGGGCGTTCCGGCGTGCTTAATATGGCCCGTGACTTCTCATGTGCCATCACCACAGGAGAGAACGAGTTGCTTTCTTCAGCTGAAGGGTTGCCTTGTCATATTTTTGGGGCGCACCTTATGACCGGTGCGATGACAGAACTTCATGCTGATTTGGCGGATGGAGACGCGTTCCTTCATAATGACCCTTACCGTGGCAACAGTCATGCAGCAGATCATACCATTTTGGTACCTGTATTTTTTGAGGGTGAACATATGTTTACGACTTTAGCTAAGGCGCATCAGGCAGACGCTGGTAATAGTGAGCCCTCCACCTACATGCCGTTCGCTAAGGACGTGTACCAAGAAGGTGCGATTGTATTCCCGTGTGTCCGTGTCCAGAAGGACCGTCAGGATGTGGCCGACATCATCCGTATGTGTCGCAGCCGCATCCGTATTCCCGATCAATGGTATGGAGACTATTTGGCCATGGTGGGCGCCGCTCGTGTTGCCGAGGCTCGTTTGAAAGAATTATGTGAGCGTTACGGGAAGGATATTGTCAAGCAATTTATCAAGGACTGGATGGACTATAGTGAAGAGAAGATGGCTCAAGCGATCGCTAAACTGCCCGCCGGAACGACTCTGGGGATCGGAAAGCATGATCCAATCGAAGGGATCTTACCTGATGGCGTTGAGATCCGCGTTAAGATCACGGTCGATCCTGCCGGAGGCCGTGTAAAACTTGATTTGACTGATAATATTGATTGCGTCCCAGCTGGTATCAACGAATCCGAGGCTTGTACCGTGTCGAACGTCATGACAGGGGTGTTTAATTCACTTGAATCGGGCATTCCTGCTAATAGTGGCTCGTTTCGCCGCATTGAACTTCTTTTGCGCGATAACTGCATCGTGGGTCGCCCTCAATTCCCGCACTCTACCTCCGTAGCCACGACAAATATCGGGGATCGCCTTACCGTGACCACACAGAAGGCGATTGCAGATGCTTGGGACGGGTTCGGTGCAGCTGAAGGGGCCACGGGGTTGGGTCCGGGATTTAGCGTAGTGTCTGGCACAGATCGCCGTCAGAATGACGCGGCATTTGTCAACCAAGTATTTCTTGGCAGCCAGGGTGGCCCAGCAAACCCAGACTTTGATGGGTGGGTCACGTATGGGCTTGCTGTCGCCGCGGGCTTAATGTTCCGCGATTCAGTCGAATTAAGCGAGCTTAAGTACCCGTTTCGCGTGGGTGAGTTACGCATTCGCCAAGATAGCGAGGGCGCCGGTCGTCGTCGTGGGGCCCCCGGTGCTACCGTGCATTTCGGGCCTAAGTGGGATCCCATGGAAGTTGCTTATGTAACAGACTGCGTCTCCTTTCCACCGCGTGGGACACAGGGCGGATTGCCGGCGGCCCGCAATATTCCATTTAAGTTGGATCGTGATGGTAAGGAAACCGAAATTCGTCCATTGGGAACAATCACGCTTCAACCGGGTGAGGAAATCGGCCAGCATTCCACTGGAGGAGGTGGATATGGCCCCGCTTTCGAGCGCGAGACAGAGCGCGTCCGCCAAGATGTCTTGTCAGGATTCGTGTCATTCGAGCGTGCTCGTGAGGTGTATGGGGTCGCCTTTACCAATGAGCAAGCTACAGCTGAATTGCAGATTGATGCGGCTGAAACGTCCCGCCTTCGTGCCCGCCATGCGAGCGCTTAA-3’

Aminotransferase gene sequence for expression vector:

5’-AGTCGCCAACAAGCGTTATGGAGTGCGCAAGCTCACATGCCAACTGTCTTGGCTAACGAACCTACCGTGATCGTCGAGGCACATGGCGCGTATATCACGACGGACAAAGGCGAACGCTACTTGGATGGCGCGGGTGGGCTTTGGTATGCAAACGTCGGGCATGGACGTGAAGAGATTGCCGAGGTGGCCGCTGCCCAGATGAAAAAGTTAGAGACCTGGCATGTCTTTGGCCGTTATTTGAATGATCGCGCAGTGGAGCTGGCGGAGAAAATTGCGGCGCTTGCTCCAATCGTGGACCCTAAGGTAATTTTGACAAGCGGCGGTAGTGATTCAGTGGATATGGCATTGAAATTGGCTCGTCGTCATTGGCAATTACAGGAGAAGTTTGAAAAGCTGACCATTGTAAGCCGTCATAATAGCTACCACGGTTTACACGCGTTCGGTACGTCAGTCGCGGGTCTGGAATTCAATCGTGTTGGACATGGTCCCGGACCCTTAATCCCTGACACGTTGTTGGTGGACCCCTTTGACATCGATCTGGTCGAAAAAACCATTCGCGACTTCGGAGGCGAACGCATTGCGGCTTTTATCGCTGAGCCGGTGATGGGAACAGGGGGCCTGGTTCCTCCGCCCGCTGGTTATTTCAAGCGCATCAAAGAATTGGCTGCTGAGTACGATTTTCTGGTAGTTGCAGACGAAGTGATTACCGGGTTTGGTCGCTTAGGTACTTGGTTTGCAAGCGAACGCTTTGATATCCAACCGGATATGATCACCTTCGCAAAGGGGATTACCAGTGGCTACATGCCGCTTGGAGGGGTCCTTGTGGCCCCTAAAATTTGGAAACAGTTCTTCGAAGGGCAGGACGCACCAATTCTTCATCAAGGATTAACATATTCCGGCCATGCTACCGCCGCAGCGGTGGCTCTGAAAAATTTAGAGATCTTAGAACGTGAGGACCTTCTGGGACGTGTTCGCTCTTTAGAGCCTATCTTAGCTCAGGAACTGGAATCGTTGCGTGGCACTCCGGGGGTTCAAGATGTGCGTTATGTGGGTCTGATGGGCGGCGTTGATCTTGCTCCCGGGATTAGTGGTGTAGAGGTGGTCGCCGAAATGGAACGTCGTGGTGTGCACTTACGCAACTTGCCAAACGATATTTTAATGATTAGCCCCCCGTTTATCGTAACGCAGGATGAATTACGTCTGATCGTTAGCACAATTCGCGATTCCCTTTCAACAGTTTTGTCGCGCCATTGA-3’

### Enzyme assays

Aminotransferase assays were performed using 2 mm NAD^+^, 0.2 mM pyruvate, 0.05 mM pyridoxal 5’-phosphate, 5 U/mL *Bacillus subtilis* alanine dehydrogenase (Sigma-Aldrich), and 0.015 mg/mL aminotransferase in 100 mM phosphate buffer (0.724 g/L KH_2_PO_4_, 16.49 g/L K_2_HPO_4_), pH 8.0. This assay relied on the formation of alanine from pyruvate via 6AT transamination, which was then oxidatively deaminated by alanine dehydrogenase (ADH) and NAD^+^, regenerating pyruvate while forming NADH, the latter causing an increase in absorbance at 340 nm which was used to track 6AT activity.

ATPase assays were performed using 5 mM ATP, 5 mM phosphoenolpyruvate, 0.2 mM NADH, 1.67 units of rabbit muscle pyruvate kinase/lactate dehydrogenase cocktail (Sigma), and 0.045 mg/mL CapAB in 10 mM HEPES, 5 mM MgCl_2_, 5% glycerol, pH 8.0. 100 mM stocks were prepared for relevant substrates (phosphoenolpyruvate, ATP, NADH), adjusted to pH 8.0, and stored at -80°C. ATPase assays were started by adding a mixture of caprolactamase and lactam substrate to a mixture containing ATP and coupling agents (phosphoenolpyruvate, NADH, pyruvate kinase/lactate dehydrogenase). In the first step of this assay, ADP produced by CapAB reacted with phosphoenolpyruvate via the pyruvate kinase, which regenerated ATP and produced pyruvate. Then, lactate dehydrogenase reduced pyruvate to lactate using NADH, causing a decrease in absorbance at 340 nm which was used to track CapAB activity. 6AT and CapAB assays were performed in 96-well plates and analyzed using a Tecan plate reader at room temperature (∼25°C) to monitor NADH via absorbance at 340 nm. Rates were calculated by subtracting controls lacking enzyme.

For ^1^H NMR and ^1^H,^13^C-HSQC experiments, samples were prepared in 2 mM HEPES or 10 mM phosphates buffer (0.886 mM KH_2_PO_4_, 9.113 mM K_2_HPO_4_) pH 8.0, 10 mM MgCl_2_ and, when applicable, 5 mM ATP, 50 mM ammonium bicarbonate, 0.045 or 0.283 mg/mL caprolactamase, and 20 mM of either caprolactam, δ-valerolactam (Neta), N-methylhydantoin (Fisher), or N-methylcaprolactam (Aldrich) unless otherwise specified. 5% (v/v) D2O was added to each sample, reducing final substrate concentrations by 5%. Samples lacking bicarbonate were prepared in an anaerobic chamber after equilibrating buffers inside the chamber for at least 24 hours. Enzyme was added to reaction mixtures inside the chamber, and reaction mixtures were then placed in sealed NMR tubes. All NMR spectra were recorded on a Bruker Avance III spectrometer operating at 600 MHz (^1^H) and equipped with a 5mm H-P/C/N-D quadruple-resonance cryoprobe. Sample temperature was held at 25°C throughout the experiments. To monitor reaction progression, 1D ^1^H spectra and 2D ^1^H,^13^C-HSQC spectra were recorded using standard Bruker parameters. Data were analyzed using Bruker TopSpin (v3.7.0). To calculate concentration, the maximum substrate peak area was assigned to the initial concentration and the minimum substrate peak area after 20 hours was subtracted from initial peak area, and the difference was set as the maximum concentration of the corresponding product.

The following chemical shift ranges were generally used to calculate ^1^H NMR peak areas: 2.34–2.43 ppm (caprolactam); 2.06–2.15 ppm (6-aminohexanoic acid); 8.41–8.42 ppm (ATP); 8.42–8.43 ppm (ADP); 2.22–2.25 ppm (δ-valerolactam); 2.12–2.16 ppm (5-aminopentanoic acid); 3.97–4.02 ppm (N-methylhydantoin); 3.73–3.75 ppm (N-carbamoylsarcosine); 1.60–1.69 ppm (N-methylcaprolactam). The protons corresponding to each of these chemical shifts are indicated in Fig. S6G. Best fit curves to calculate initial rates of caprolactamase activity according to ^1^H NMR peak areas were generated using Origin 2020 with data fit to an exponential growth equation: y = y_0_ + Ae^R^_0_^x^.

### Protein structural alignment

The structure of CapAB was generated using AlphaFold (v3) (48). The crystal structure of *Pj*CapAB used for alignment has PDB accession code 6YRA. Structure alignment was generated using PyMol (v2.4.0).

### Bioinformatic pipeline for putative caprolactamase prediction

Sequences from the hydantoinase A and B domains were downloaded from InterPro (https://www.ebi.ac.uk/interpro/) as FASTA files on August 10, 2025 and CAP02 CapAB subunit sequences were appended. pHMMER (v3) was run in Ubuntu (v20.04.6) with experimentally validated caprolactamases as queries and appended InterPro FASTA files as databases. Python scripts used for bioinformatic prediction of caprolactamases can be accessed at (https://github.com/driverakohr/Caprolactamase-prediction-pipeline/blob/main/Full-pipeline). Scripts were run using a Python (v3.8.10) virtual environment in Ubuntu (v20.04.6). The Sankey diagram was created using sankeymatic.com. Multiple sequence alignments were performed using ClustalW (v2.1) (79) and visualized using ESPript (v3.2) (80). Phylogenetic trees were constructed from ClustalW .nhx outputs and visualized using iTOL (v7) (81).

## Data availability

*Paenarthrobacter* sp. CAP02 caprolactamase CapA and CapB protein sequences can be found in the NCBI database under accession numbers MEQ4564362.1 and MEQ4564363.1, respectively. *Paenarthrobacter* sp. CAP02 6-aminohexanoic acid aminotransferase protein sequence can be found in the NCBI database under accession number MEQ4568388.1. The mass spectrometry proteomics data have been deposited to the ProteomeXchange Consortium via the PRIDE partner repository with the dataset identifier PXD075339 and 10.6019/PXD075339. The full interactive taxonomy sunburst plot for predicted caprolactamases can be accessed at (https://github.com/driverakohr/Caprolactamase-prediction-pipeline/blob/main/taxonomy_sunburst.html).

## ACKNOWLEDGEMENTS

This work was funded thanks to the University of Wisconsin–Madison Biotechnology Training Program grant NIH 5 T32 GM135066 (D.A.R.-K., D.R.-R., and B.G.F., Director), the University of Wisconsin–Madison Office of the Vice Chancellor for Research, College of Agricultural and Life Sciences, Departments of Bacteriology and Biochemistry. B.G.F. was a fellow of the Stellenbosch Institute for Advanced Study while this work was completed. We thank GeneWiz for providing plasmid construction services and the Dane County Schools Consortium for the undergraduate training provided through the Youth Apprenticeship Program (L.T. and P.V.). We thank the University of Wisconsin–Madison Office Nuclear Magnetic Resonance Facility at Madison (NMRFAM) for their assistance with NMR experiments and the Biotechnology Center Mass Spectrometry Core Facility for conducting mass spectrometry proteomics experiments. We thank Caitlyn Allen and Jose Sanchez Gallego for providing *Paenarthrobacter* sp. UW852.

## REFERENCES

1. ChemAnalyst. Caprolactam Market Size, Growth, Analysis & Forecast, 2032. https://www.chemanalyst.com/industry-report/caprolactam-market-100 (accessed November 19, 2025).

2. Some chemicals used in plastics and elastomers. IARC Monographs on the Evaluation of Carcinogenic Risk of Chemicals to Humans, vol. 39. International Agency for Research on Cancer 1986.

3. Caprolactam. United States Environmental Protection Agency, 2016. https://www.epa.gov/sites/default/files/2016-09/documents/caprolactam.pdf

4. Caprolactam. Office of Environmental Health Hazard Assessment, 2013. https://oehha.ca.gov/sites/default/files/media/downloads/crnr/caprolactam2013.pdf

5. Canova, J. L.; Muthig, M. G. The Effect of Latex Gloves and Nylon Cord on Ground Water Sample Quality. Groundwater Monit. Remediat. 1991, 11, 98–103.

6. Curti, C.; D’Huart, E.; Lamy, E.; Primas, N.; Fersing, C.; Bornet, C.; Martin, N.; Pourroy, B.; Vanelle, P. Evaluation of parenteral diluent contamination by caprolactam. Am. J. Health-Syst. Pharm. 2024, 81 (23), e770–e776.

7. Bustos, J.; Sendón, R.; Sánchez, J. J.; Paseiro, P.; Eugenia Cirugeda, M. Migration of ε-caprolactam from nylon cooking utensils: validation of a liquid chromatography-ultraviolet detection method. Eur. Food. Res. Technol. 2009, 230, 303–313.

8. Health and environmental effects document for caprolactam. United States Environmental Protection Agency, 1988. https://nepis.epa.gov/Exe/ZyPDF.cgi/9100RGO7.PDF?Dockey=9100RGO7.PDF

9. ε-caprolactam. European Chemicals Agency. https://echa.europa.eu/et/registration-dossier/-/registered-dossier/15939/5/3/4#:~:text=Biodegradation%20in%20soil,-Currently%20viewing:&text=epsilon%2DCaprolactam%20is%20readily%20biodegradable,no%20further%20studies%20are%20performed

10. Fortmann, L.; Rosenberg, A. Fate of ɛ-caprolactam in the aquatic environment. Chemosphere 1984, 13 (1), 53–65.

11. Baxi, N. N. Influence of ε-caprolactam on growth and physiology of environmental bacteria. Ann. Microbiol. 2013, 63, 1471–1476.

12. Yu, Y.; Li, X.; Wang, Z.; Rong, J.; Wang, K.; Huo, Y.; Geng, Y.; Li, Y.; Wen, X. Effects of Caprolactam Wastewater on Algal Growth and Nutrients Removal by *Arthrospira platensis*. Appl. Sci. 2022, 12, 227.

13. Kalinová, J. P.; Tříska, J.; Vrchotová, N.; Novák, J. Uptake of caprolactam and its influence on growth and oxygen production of *Desmodesmus quadricauda* algae. Environ. Pollut. 2016, 213, 518–523.

14. Tuma, S. N.; Orson, F.; Fossella, F. V.; Waidhofer, W. Seizures and Dermatitis After Exposure to Caprolactam. Arch. Intern. Med. 1981, 141 (11), 1544–1545.

15. Hasegawa, K.; Knegt, E.; Bruinsma, J. Caprolactam, a light-promoted growth inhibitor in sunflower seedlings. Phytochem. 1983, 22, 2611–2612.

16. Tin, W. W. T.; Hayashi, H.; Otomatsu, T.; Hirose, K.; Hasegawa, K.; Shigemori, H. Caprolactam, an inhibitory allelochemical exuded from germinating buckwheat (*Fagopyrum esculentum*) seeds. Heterocycles 2009, 78 (5), 1217–1222.

17. Kalinová, J. P.; Tříska, J.; Vrchotová, N.; Moos, M. Verification of presence of caprolactam in sprouted achenes of *Fagopyrum esculentum* Moench and its influence on plant phenolic compound content. Food Chem. 2014, 157, 380–384.

18. Otzen, M.; Palacio, C.; Janssen, D. B. Characterization of the caprolactam degradation pathway in *Pseudomonas jessenii* using mass spectrometry-based proteomics. Appl. Microbiol. Biotechnol. 2018, 102 (15), 6699–6711.

19. Rivera-Kohr, D. A.; Rodriguez-Ramos, D.; Tanner, L.; Vo, P.; Thalpur, N. A.; Nielsen-Fox, H. C.; Shatara, F. J.; Bingman, C. A.; Hou, L.; Fox, B. G.; Majumder, E. L.-W. Draft genome of the caprolactam-degrading *Paenarthrobacter* sp. CAP02 isolated from a landfill. Microbiol. Resour. Announc. 2024, 13, e00650-24.

20. Kinoshita, S.; Kageyama, S.; Iba, K.; Yamada, Y.; Okada, H. (1975). Utilization of a Cyclic Dimer and Linear Oligomers of ε-Aminocaproic Acid by *Achromobacter guttatus* KI 72. Agric. Biol. Chem. 1975, 39 (6), 1219–1223.

21. Hong, S.; Park, G.; Khan, A. R.; Jung, B. K.; Park, Y.; Yoo, N.; Lee, C.; Park, C. K.; Shin, J. Draft Genome Sequence of Caprolactam-Degrading *Pseudomonas putida* Strain SJ3. Genome Announc. 2015, 3, 10.1128/genomea.00810-15.

22. Esikova, T. Z.; Akatova, E. V.; Taran, S. A. Bacteria that degrade low-molecular linear epsilon-caprolactam oligomers. Appl. Biochem. Microbiol. 2014, 50, 463–470.

23. Esikova, T. Z.; Akatova, E. V.; Solyanikova, I. P. Epsilon-Caprolactam-and Nylon Oligomer-Degrading Bacterium *Brevibacterium epidermidis* BS3: Characterization and Potential Use in Bioremediation. Microorganisms 2023, 11, 373.

24. Baxi, N. N.; Patel, S.; Hansoti, D. An *Arthrobacter citreus* strain suitable for degrading ε-caprolactam in polyamide waste and accumulation of glutamic acid. AMB Expr. 2019, 9, 161.

25. Baxi, N. N.; Shah, A. ε-Caprolactam-degradation by *Alcaligenes faecalis* for bioremediation of wastewater of a nylon-6 production plant. Biotechnol. Lett. 2002, 24, 1177–1180.

26. Park, G.-S.; Chu, J.-H.; Hong, S.-J.; Kwak, Y.; Khan, A. R.; Jung, B. K.; Ullah, I.; Shin, J. H. Complete genome sequence of the caprolactam-degrading bacterium *Pseudomonas mosselii* SJ10 isolated from wastewater of a nylon 6 production plant. J. Biotechnol., 2014, 192, 263–264.

27. Mehta, S. K.; Panchal, P. A.; Butala, B. N.; Sane, S. A. *Bacillus cereus* mediated ε-caprolactam degradation: an initiative for waste water treatment of Nylon-6 production plant. J. Bioremediat. Biodegrad. 2014, 5 (5), 1000230.

28. Rajoo, S.; Ahn, J. O.; Lee, H. W.; Jung, K. J. Isolation and characterization of a novel ε-caprolactam-degrading microbe, *Acinetobacter calcoaceticus*, from industrial wastewater by chemostat-enrichment. Biotechnol. Lett. 2013, 35, 2069–2072.

29. Wang, C.-C.; Lee, C.-M. Isolation of the ɛ-caprolactam denitrifying bacteria from a wastewater treatment system manufactured with acrylonitrile–butadiene–styrene resin. J. Hazard. Mater. 2007, 145 (1–2), 136–141.

30. Grischenkov, V. G.; Aminov, R. I.; Boronin, A. M. Competitive interactions in mixed cultures of isogenic strains *Pseudomonas putida* BS394 carrying various natural plasmids of caprolactam utilization. Mikrobiologiâ 1993, 62 (3), 460–469.

31. Kulkarni, R.; Kanekar, P. Effects of some curing agents on phenotypic stability in *Pseudomonas putida* degrading ε-caprolactam. World J. Microbiol. Biotechnol. 1997, 14, 255–257.

32. Kulkarni, R. S.; Kanekar, P. P. Bioremediation of epsilon-caprolactam from nylon-6 waste water by use of *Pseudomonas aeruginosa* MCM B-407. Curr Microbiol. 1998, 37 (3), 191–194.

33. Fukumura, T. Bacterial breakdown of ε-caprolactam and its cyclic oligomers. Plant Cell Physiol. 1966, 7 (1), 93–104.

34. Iizuka, H.; Tanabe, I.; Fukumura, T.; Kato, K. Taxonomic study on the ε-caprolactam-utilizing bacteria. J. Gen. Appl. Microbiol. 1967, 13, 125.

35. Esikova, T. Z.; Taran, S. A. A novel strain *Gulosibacter* sp. BS4 degrading epsilon-caprolactam and Nylon-6 oligomers. Microbiol. 2016, 85, 642–645.

36. Esikova, T. Z.; Anokhina, T. O.; Suzina, N. E.; Shushkova, T. V.; Wu, Y.; Solyanikova, I. P. Characterization of a New *Pseudomonas putida* Strain Ch2, a Degrader of Toxic Anthropogenic Compounds Epsilon-Caprolactam and Glyphosate. Microorganisms 2023, 11, 650.

37. Gvozdyak, P. I.; Dmitrenko, G. N. New *Pseudomonas fluorescens* strain capable of nitrate degradation and caprolactam degradation in waste water. Russian Patent SU 1615175, 1990, 23.

38. Rotmistrov, M. N.; Roĭ, A. A.; Gvozdiak, P. I. Characteristics of spore-forming bacteria of the genus *Bacillus* that break down caprolactam. Mikrobiologiia 1975, 44 (4), 727–731.

39. Jessica, Z.; De Giani, A.; Massimiliano, R.; Margherita, F.; Di Gennaro, P. Who inhabits the built environment? A microbiological point of view on the principal bacteria colonizing our urban areas. Front. Microbiol. 2024, 15, 1380953.

40. Marjanovic, A.; Rozeboom, H. J.; de Vries, M. S.; Mayer, C.; Otzen, M.; Wijma, H. J.; Janssen, D. B. Catalytic and structural properties of ATP-dependent caprolactamase from *Pseudomonas jessenii*. Proteins 2021, 89, 1079–1098.

41. Mus, F.; Eilers, B. J.; Alleman, A. B.; Kabasakal, B. V.; Wells, J. N.; Murray, J. W.; Nocek, B. P.; DuBois, J. L.; Peters, J. W. Structural basis for the mechanism of ATP-dependent acetone carboxylation. Sci. Rep. 2017, 7, 7234.

42. Weidenweber, S.; Schühle, K.; Demmer, U.; Warkentin, E.; Ermler, U.; Heider, J. Structure of the acetophenone carboxylase core complex: prototype of a new class of ATP-dependent carboxylases/hydrolases. Sci. Rep. 2017, 7, 39674.

43. Palacio, C. M.; Rozeboom, H. J.; Lanfranchi, E.; Meng, Q.; Otzen, M.; Janssen, D. B. Biochemical properties of a *Pseudomonas* aminotransferase involved in caprolactam metabolism. FEBS J. 2019, 286, 4086–4102.

44. Caprolactam degradation - Reference pathway. Kyoto Encyclopedia of Genes and Genomes.

45. MIGS Cultured Bacterial/Archaeal sample from *Paenarthrobacter* sp. UW852. National Center for Biotechnology Information.

46. Sayers, E. W.; Beck, J.; Bolton, E. E.; Brister, J. R.; Chan, J.; Connor, R.; Feldgarden, M.; Fine, A. M.; Funk, K.; Hoffman, J.; Kannan, S.; Kelly, C.; Klimke, W.; Kim, S.; Lathrop, S.; Marchler-Bauer, A.; Murphy, T. D.; O’Sullivan, C.; Schmieder, E.; Skripchenko, Y.; Stine, A.; Thibaud-Nissen, F.; Wang, J.; Ye, J.; Zellers, E.; Schneider, V. A.; Pruitt, K. D. Database resources of the National Center for Biotechnology Information in 2025. Nucleic Acids Res. 2025, 53 (D1), D20–D29.

47. Abramson, J.; Adler, J.; Dunger, J.; Evans, R.; Green, T.; Pritzel, A.; Ronneberger, O.; Willmore, L.; Ballard, A. J.; Bambrick, J.; Bodenstein, S.W.; Evans, D. A.; Hung, C.-C.; O’Neill, M.; Reiman, D.; Tunyasuvunakool, K.; Wu, Z.; Žemgulytė, A.; Arvaniti, E.; C. B.; Bertolli, O.; Bridgland, A.; Cherepanov, A.; Congreve, M.; Cowen-Rivers, A. I.; Cowie, A.; Figurnov, M.; Fuchs, F. B.; Gladman, H.; Jain, R.; Khan, Y.A.; Low, C. M. R.; Perlin, K.; Potapenko, A.; Savy, P.; Singh, S.; Stecula, A.; Thillaisundaram, A.; Tong, C.; Yakneen, S.; Zhong, E. D.; Zielinski, M.; Žídek, A.; Bapst, V.; Kohli, P.; Jaderberg, M.; Hassabis, D.; Jumper, J. M. Accurate structure prediction of biomolecular interactions with AlphaFold 3. Nature 2024, 630, 493–500.

48. Blum, M.; Andreeva, A.; Florentino, L. C.; Chuguransky, S. R.; Grego, T.; Hobbs, E.; Pinto, B. L.; Orr, A.; Paysan-Lafosse, T.; Ponamareva, I.; Salazar, G. A.; Bordin, N.; Bork, P.; Bridge, A.; Colwell, L.; Gough, J.; Haft, D. H.; Letunic, I.; Llinares-López, F.; Marchler-Bauer, A.; Meng-Papaxanthos, L.; Mi, H.; Natale, D. A.; Orengo, C. A.; Pandurangan, A. P.; Piovesan, D.; Rivoire, C.; Sigrist, C. J. A.; Thanki, N.; Thibaud-Nissen, F.; Thomas, P. D.; Tosatto, S. C. E.; Wu, C. H.; Bateman, A. InterPro: the protein sequence classification resource in 2025. Nucleic Acids Res. 2025, 53 (D1), D444–D456.

49. Finn, R. HMMER: Fast and sensitive sequence similarity searches. European Bioinformatics Institute (EMBL-EBI); 2018.

50. Dueñas, M. A.; Craig, R. J.; Gallaher, S. D.; Moseley, J. L.; Merchant, S. S. Leaky ribosomal scanning enables tunable translation of bicistronic ORFs in green algae. Proc. Natl. Acad. Sci. U S A 2025, 122 (9), e2417695122.

51. Dutta, A.; Paul, S.; Dutta, C. GC-rich intra-operonic spacers in prokaryotes: Possible relation to gene order conservation. FEBS Letters 2010, 584 (22), 4633–4638.

52. Huber, M.; Vogel, N.; Borst, A.; Pfeiffer, F.; Karamycheva, S.; Wolf, Y. I.; Koonin, E. V.; Soppa, J. Unidirectional gene pairs in archaea and bacteria require overlaps or very short intergenic distances for translational coupling via termination-reinitiation and often encode subunits of heteromeric complexes. Front. Microbiol. 2023, 14.

53. Watanabe, T.; Abe, K.; Ishikawa, H.; Iijima, Y. Bovine 5-oxo-L-prolinase: simple assay method, purification, cDNA cloning, and detection of mRNA in the coronary artery. Biol Pharm. Bull. 2004, 27, 288–294.

54. Sass, J. O.; Gemperle-Britschgi, C.; Tarailo-Graovac, M.; Patel, N.; Walter, M.; Jordanova, A.; Alfadhel, M.; Barić, I.; Çoker, M.; Damli-Huber, A.; Ali Faqeih, E.; García Segarra, N.; Geraghty, M. T.; Magne Jåtun, B.; Kalkan Uçar, S.; Kriewitz, M.; Rauchenzauner, M.; Bilić, K.; Tournev, I.; Till, C.; van Karnebeek, C. D. M. Unravelling 5-oxoprolinuria (pyroglutamic aciduria) due to bi-allelic OPLAH mutations: 20 new mutations in 14 families. Mol. Genet. Metab. 2016, 119, 44–49.

55. Ye, G.; Breslow, E.; Meister, A. The amino acid sequence of rat kidney 5-oxo-L-prolinase determined by cDNA cloning. J. Biol. Chem. 1996, 271, 32293–32300.

56. Kumar, A.; Bachhawat, A. K. OXP1/YKL215c Encodes an ATP-dependent 5-oxoprolinase in *Saccharomyces cerevisiae*: functional characterization, domain structure and identification of actin-like ATP-binding motifs in eukaryotic 5-oxoprolinases. FEMS Yeast Res. 2010, 10, 394–401.

57. Sluis, M. K.; Larsen, R. A.; Krum, J. G.; Anderson, R.; Metcalf, W. W.; Ensign, S. A. Biochemical, molecular, and genetic analyses of the acetone carboxylases from *Xanthobacter autotrophicus* strain Py2 and *Rhodobacter capsulatus* strain B10. J. Bacteriol. 2002, 184, 2969–2977.

58. Ebenau-Jehle, C.; Thomas, M.; Scharf, G.; Kockelkorn, D.; Knapp, B.; Schühle, K.; Heider, J.; Fuch, G. Anaerobic metabolism of indoleacetate. J. Bacteriol. 2012, 194, 2894–2903.

59. Watabe, K.; Ishikawa, T.; Mukohara, Y.; Nakamura, H. Cloning and sequencing of the genes involved in the conversion of 5-substituted hydantoins to the corresponding L-amino acids from the native plasmid of *Pseudomonas* sp. strain NS671. J. Bacteriol. 1992, 174, 962–969.

60. Thompson, M. G.; Valencia, L. E.; Blake-Hedges, J. M.; Cruz-Morales, P.; Velasquez, A. E.; Pearson, A. N.; Sermeno, L. N.; Sharpless, W. A.; Benites, V. T.; Chen, Y.; Baidoo, E. E. K.; Petzold, C. J.; Deutschbauer, A. M.; Keasling, J. D. Omics-driven identification and elimination of valerolactam catabolism in *Pseudomonas putida* KT2440 for increased product titer. Metab. Eng. Commun. 2018, 9, e00098.

61. Ogawa, J; Kim, J. M.; Nirdnoy, W.; Amano, Y.; Yamada, H.; Shimizu, S. Purification and characterization of an ATP-dependent amidohydrolase, N-methylhydantoin amidohydrolase, from *Pseudomonas putida* 77. Eur. J. Biochem. 1995, 229, 284–290.

62. Syldatk, C.; May, O.; Altenbuchner, J.; Mattes, R.; Sieman, M. Microbial hydantoinases – industrial enzymes from the origin of life? Appl. Microbiol. Biotechnol. 1999, 51, 293–309.

63. Niehaus, T.; Elbadawi-Sidhu, M.; de Crécy-Lagard, V.; Fiehn, O.; Hanson, A. D. Discovery of a widespread prokaryotic 5-oxoprolinase that was hiding in plain sight. J. Biol. Chem. 2017, 292, 16360–16367.

64. Schühle, K.; Nies, J.; Heider, J. An indolacetate-CoA ligase and a phenylsuccinyl-CoA transferase involved in anaerobic metabolism of auxin. Environ. Microbiol. 2016, 18, 3120–3132.

65. Alexandre, G. Movement of bacteria in the soil and the rhizosphere. Appl. Environ. Microbiol. 2025, 91, e00246–25.

66. Linares-Otoya, L.; Shirkey, J. D.; Chhetri, B. K.; Mira, A.; Biswas, A.; Neff, S. L.; Linares-Otoya, M. V.; Chen, Y.; Campos-Florian, J. V.; Ganoza-Yupanqui, M. L.; Jeffrey, P. D.; Hughson, F. M.; S. Donia, M. S. Discovery of a widespread chemical signalling pathway in the *Bacteroidota*. Nature 2025, 646, 423–432.

67. White, K. N.; Tenney, K.; Crews, P. The Bengamides: A Mini-Review of Natural Sources, Analogues, Biological Properties, Biosynthetic Origins, and Future Prospects. J. Nat. Prod. 2017, 80 (3), 740–755.

68. Kim, S. Y.; Shin, M.-S.; Kim, G. J.; Kwon, H.; Lee, M. J.; Han, A.-R.; Nam, J.-W.; Jung, C.-H.; Kang, K. S.; Choi, H. Inhibition of A549 Lung Cancer Cell Migration and Invasion by Ent-Caprolactin C via the Suppression of Transforming Growth Factor-β-Induced Epithelial—Mesenchymal Transition. Mar. Drugs 2021, 19 (8), 465.

69. Kanagawa, K.; Negoro, S.; Takada, N.; Okada, H. Plasmid dependence of *Pseudomonas* sp. strain NK87 enzymes that degrade 6-aminohexanoate-cyclic dimer. J. Bacteriol. 1989, 171 (6), 3181–3186.

70. Clemente-Jiménez, J. M.; Martínez-Rodríguez, S.; Rodríguez-Vico, F.; Heras-Vázquez, F. J. Optically pure alpha-amino acids production by the “Hydantoinase Process”. Recent Pat. Biotechnol. 2008, 2 (1), 35–46.

71. Zhang, Z.; Chen, J.; Wang, Y.; Li, A. Biocatalytic Conversion of Caprolactam to 1,6-Hexanediamine: A Novel Route for Nylon Monomer Production. ACS Catal. 2025, 15, XXX, 18917–18931.

72. Meng, Q.; Ramírez-Palacios, C.; Capra, N.; Hooghwinkel, M. E.; Thallmair, S.; Rozeboom, H. J.; Thunnissen, A.-M. W. H.; Wijma, H. J.; Marrink, S. J.; Janssen, D. B. Computational Redesign of an ω-Transaminase from *Pseudomonas jessenii* for Asymmetric Synthesis of Enantiopure Bulky Amines. ACS Catal. 2021, 11 (17), 10733–10747.

73. Romero-Fernandez, M.; Heckmann, C. M.; Paradisi, F. Biocatalytic Production of a Nylon 6 Precursor from Caprolactone in Continuous Flow. ChemSusChem 2022, 15, e202200811.

74. Turk, S. C. H. J.; Kloosterman, W. P.; Ninaber, D. K.; Kolen, K. P. A. M.; Knutova, J.; Suir, E.; Schürmann, M.; Raemakers-Franken, P. C.; Müller, M.; de Wildeman, S. M. A.; Raamsdonk, L. M.; van der Pol, R.; Wu, L.; Temudo, M. F.; van der Hoeven, R. A. M.; Akeroyd, M.; van der Stoel, R. E.; Noorman, H. J.; Bovenberg, R. A. L.; Trefzer, A. C. Metabolic Engineering toward Sustainable Production of Nylon-6. ACS Synth. Biol. 2016, 5 (1), 65–73.

75. Fedorchuk, T. P.; Khusnutdinova, A. N.; Evdokimova, E.; Flick, R.; Di Leo, R.; Stogios, P.; Savchenko, A.; Yakunin, A. F. One-Pot Biocatalytic Transformation of Adipic Acid to 6-Aminocaproic Acid and 1,6-Hexamethylenediamine Using Carboxylic Acid Reductases and Transaminases. J. Am. Chem. Soc. 2020, 142, 2, 1038–1048.

76. Qin, N.; Zhu, F.; Liu, Y.; Liu, D.; Chen, Z. De Novo Production of 1,6-Hexanediol and 1,6-Hexamethylenediamine from Glucose by Metabolic Engineered *Escherichia coli*. ACS Synth. Biol. 2025, 14, 2, 598–608.

77. Blommel, P. G.; Becker, K. J.; Duvnjak, P.; Fox, B. G. Enhanced Bacterial Protein Expression During Auto-Induction Obtained by Alteration of Lac Repressor Dosage and Medium Composition. Biotechnol. Progress 2007, 23, 585–598.

78. Fox, B. G.; Blommel, P. G. Autoinduction of protein expression. Curr. Protoc. Protein Sci. 2009, 5.23.1–5.23.18.

79. Larkin, M. A.; Blackshields, G.; Brown, N. P.; Chenna, R.; McGettigan, P. A.; McWilliam, H.; Valentin, F.; Wallace, I. M.; Wilm, A.; Lopez, R.; Thompson, J. D.; Gibson, T. J.; Higgins, D. G. Clustal W and Clustal X version 2.0. Bioinformatics 2007, 23 (21), 2947–2948.

80. Robert, X.; Gouet, P. Deciphering key features in protein structures with the new ENDscript server. Nucleic Acids Res. 2014, 42, 320–324.

81. Letunic, I.; Bork, P. Interactive Tree of Life (iTOL) v6: recent updates to the phylogenetic tree display and annotation tool. Nucleic Acids Res. 2024, 52 (W1), W78–W82.

